# Multi-omic characterisation of the prognostically significant signet ring cell state in Oesophageal Adenocarcinoma

**DOI:** 10.64898/2026.11.30.770151

**Authors:** C. William Bleaney, Syed Murtuza Baker, Shen-Hsi Yang, Barbara Nutzinger, Nigel Hammond, Ahmad Miremadi, Stephen Hayes, Yeng Ang, Oesophageal Cancer Clinical and Molecular Stratification (OCCAMS) consortium, Rebecca C Fitzgerald, Andrew D. Sharrocks

## Abstract

A subset of oesophageal adenocarcinomas (OAC) contains morphologically distinct signet ring cell populations, which confer a poorer prognosis than tumours consisting of the more common intestinal type. However, the molecular features and regulatory programmes that define this clinically important cell state remain poorly understood. Integrating spatial transcriptomics, single-nucleus RNA-seq and single-nucleus ATAC-seq, we identified a well-defined signet ring-associated malignant state characterised by a Barrett’s/goblet-like secretory programme. This signet ring-associated state occurred across different genetic subclones, indicating that its identity was not confined to a single genetically defined lineage. Signet ring cells also exhibited a distinct accessible chromatin landscape, implicating core OAC transcription factors from the HNF4 and FOX families, together with KLF5 and ATOH1, as candidate regulators. Gene expression programmes derived from the signet ring-associated population mapped to spatially restricted tumour regions and were enriched in signet ring-positive tumour tissue samples from the nationwide Oesophageal Cancer Clinical and Molecular Stratification (OCCAMS) OAC cohort. Molecular scoring within this cohort also highlighted tumours initially classified as signet ring-negative, a subset of which contained signet ring cells on expert pathological re-review. Together, these data define a molecular blueprint for the OAC signet ring cell state, linking it to a Barrett’s/goblet-like secretory programme and identifying candidate transcriptional regulators that may contribute to its emergence and maintenance.

## Introduction

Oesophageal adenocarcinoma (OAC) is a deadly disease, showing high overall prevalence yet extremely poor survival rates (Thrift, 2021). Key aetiological factors include obesity and gastro-oesophageal reflux, with the latter leading to the development of the metaplastic state known as Barrett’s oesophagus (Sharma, 2022). Subsequent mutational events trigger dysplasia and ultimate conversion into OAC. Strong support for this disease trajectory comes from recent integrated epidemiological and molecular analyses which demonstrate that intestinal metaplasia/Barrett’s oesophagus is likely the only precancer pathway preceding OAC, including cases in which Barrett’s is not clinically detectable at cancer diagnosis (Zamani et al., 2026). However, distinct OAC subtypes have been identified, including a subset classified as signet ring cell cancers (8-15% of cases) (Enlow et al., 2013, Bleaney et al., 2018). OAC patients containing signet ring cells have been shown to exhibit significantly worse prognosis with shorter survival times and poorer response to therapy (Enlow et al., 2013, Sathe et al., 2020, Corsini et al. 2021 and Tang et al. 2021), although other studies show poorer survival duration but at non-significant levels (van Hootegem et al., 2019). Despite this clinical association, it remains unclear whether signet ring differentiation in OAC reflects a genetically distinct malignant lineage, a plastic transcriptional state, or activation of mucinous/secretory programmes potentially related to Barrett’s-associated intestinal metaplasia. Defining the molecular identity of this state is therefore essential for understanding its association with poor outcome and for improving assessment of this clinically adverse OAC subtype.

Signet ring cells are found in many tumour types, especially the gastrointestinal (GI) tract, and are morphologically defined by the presence of large mucin filled vacuoles where the nucleus is pushed to the cell periphery (Wang et al., 2021). However, there is only limited evidence for robust molecular markers, especially for OAC signet ring cells. Here we performed in-depth analysis of a signet ring (SRC+) OAC case through integration of single cell transcriptomics, single cell chromatin accessibility and spatial transcriptomics to molecularly define the signet ring cell state. Using gene sets derived from this analysis, we demonstrated the broader prevalence of this molecular state among OAC patients and provide a molecular blueprint for this OAC subtype and its potential use for enhancing diagnostic efficacy.

## Materials and Methods

### Patient material

OAC samples were obtained through the OCCAMS consortium and were all scored by expert pathologists as signet ring positive (SRC+) (Supplementary Table. S7).

### Spatial Transcriptomics

Spatial transcriptomic profiling was performed using the Visium Spatial Gene Expression Reagent Kit (PN-1000189, PN-1000196, PN-1000188, and PN-1000215; 10x Genomics, Pleasanton, CA, USA) according to the manufacturer’s instructions (CG000239, Rev G). 10-µm tissue cryosections were processed on Visium Spatial Gene Expression Slides, with approximately 25–45% of the capture area occupied by tissue. Following tissue permeabilization (6 min), reverse transcription, second-strand synthesis and denaturation, cDNA amplification, and library construction were performed according to the manufacturer’s protocol. Libraries were sequenced on an Illumina Nextseq 500 (Fig. 1) or a NovaSeq 6000 (for Fig.5 and Supplementary Fig. S7) using an SP lane on flow cell (100 cycles) with a 28-10-10-90 paired-end sequencing configuration. Sequencing data were processed using Space Ranger (10x Genomics) to generate spatially resolved gene expression matrices for downstream analysis.

**Fig. 1.**
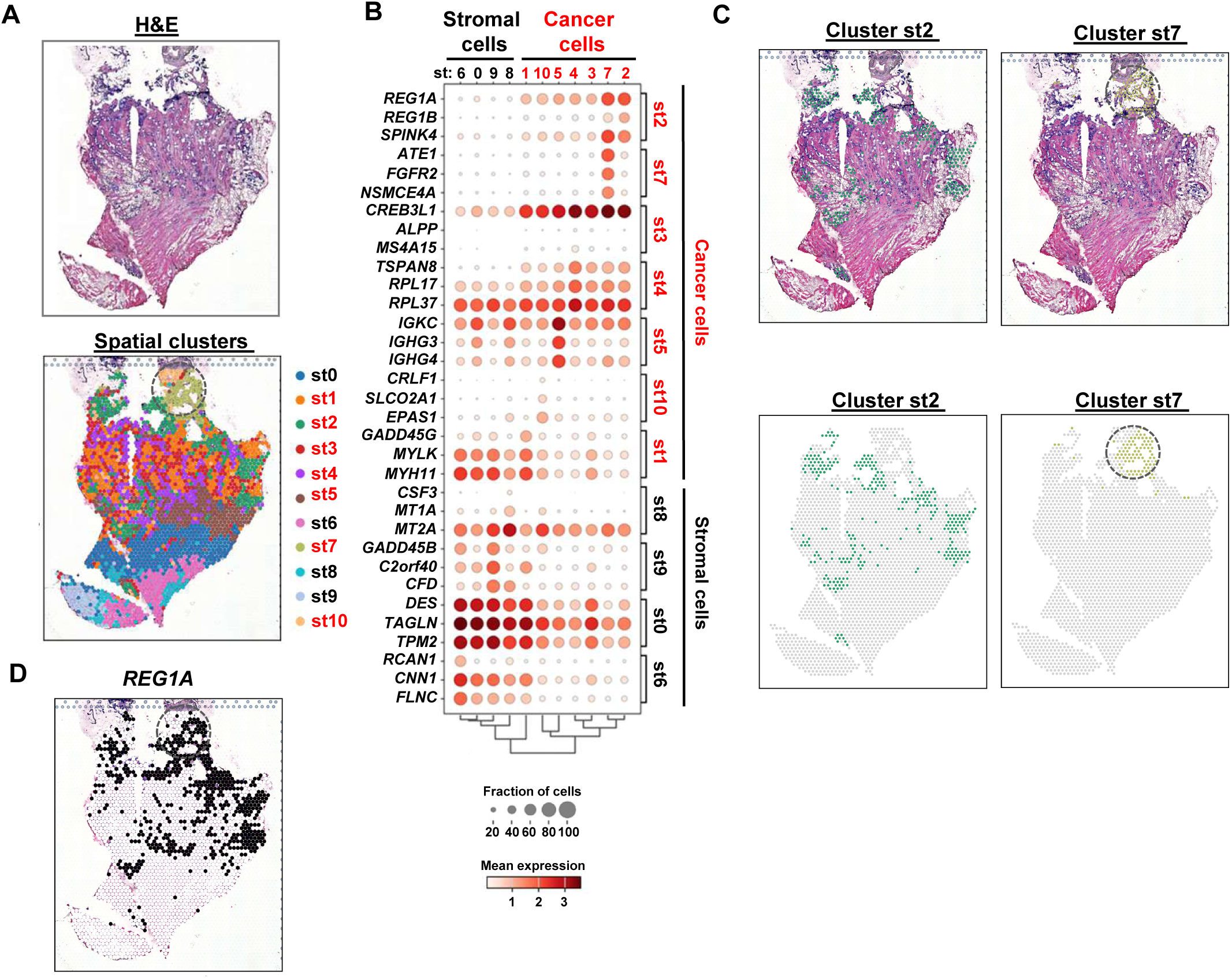
Spatial transcriptomics analysis of signet ring OAC. (A) Spatial transcriptomics-derived clusters on signet ring OAC sample (patient P1-c457). H&E-stained section is also shown (top). (B) Dotplots of the relative average expression of three representative markers for each of the spatially defined cell clusters. The fraction of cells expressing each marker and relative expression levels are represented by the size and intensity respectively, of each dot. (C) Position of cells in clusters st2 and st7 superimposed on H&E-stained section (top) or specific capture probe containing spots (bottom). (D) Expression of the cluster st2/7 marker gene, *REG1A* on the spatial transcriptomic map (in binarised format). The location of cluster st7 is circled in parts A, C and D.

### Nuclei Isolation

A 50 µm tissue cryosection was placed in 250 µL of lysis buffer containing 10 mM Tris-Cl (pH 7.4), 10 mM NaCl, 3 mM MgCl, 0.1% NP-40, 0.1% Tween-20, 0.01% digitonin, and 0.1% BSA. The tissue was homogenised using a pestle, followed by the addition of a further 250 µL of lysis buffer and pipetting 20 times. An additional 500 µL of lysis buffer was then added, and the suspension was incubated on ice for 15 min, with vortexing every 5 min.

The lysate was passed through a 15 µm Über strainer (43-70015-03; Cambridge Bioscience) and centrifuged at 1°C for 6 min. The resulting nuclei pellet was washed with 250 µL of wash buffer containing 10 mM Tris-Cl (pH 7.4), 10 mM NaCl, 3 mM MgCl, 0.1% Tween-20, and 0.5% BSA. The pellet was gently resuspended by pipetting 15 times, followed by the addition of a further 750 µL of wash buffer. The suspension was immediately centrifuged at 1°C for 6 min.

The final nuclei pellet was resuspended in 1× nuclei buffer (PN200153, 10x Genomics, Pleasanton, CA, USA) and adjusted to a target loading concentration of approximately 10,000 nuclei per sample.

### Single-cell multiome ATAC-seq and gene expression

Single-nucleus chromatin accessibility and gene expression profiling was performed using the Chromium Next GEM Single Cell Multiome ATAC and Gene Expression Reagent Kit (PN-1000281, PN-1000284, PN-1000279, and PN-1000215; 10x Genomics,

Pleasanton, CA, USA) according to the manufacturer’s instructions (CG000338, Rev E). ATAC and gene expression libraries were generated from the same nuclei and sequenced on an Illumina NovaSeq 6000 using an SP lane on flow cell for each modality with a 50-10-24-90 paired-end sequencing configuration. Sequencing data were processed using Cell Ranger ARC (10x Genomics) to generate gene expression and chromatin accessibility datasets for downstream analysis. Only the gene expression modality gave usable data.

### snATAC-seq data generation

The ATAC-seq protocol for tissue incorporated elements from the original and omni-ATAC-seq protocols (Buenrostro et al., 2013; Corces et al., 2017). Frozen tissue was handled using sterile implements on a sterile surface. 3 or 4, 2-4 mm^3^ tissue samples were minced with a scalpel and placed into 10 ml of original ATAC cold lysis buffer on ice and vortexed every 10 minutes for 1 hour. The nuclei were filtered using a 20 µm Steriflip vacuum-driven filter (Millipore, SCGP00525) and then pelleted at 500 g at 4°C for 10 minutes. The supernatant was removed and the pellet re-suspended in 1 ml cold lysis buffer and centrifuged at 500 g for 10 minutes at 4°C. The supernatant was aspirated and nuclei pellet suspended in 1 ml of ice cold PBS. Nuclei were counted and the volume containing 50,000 nuclei was centrifuged at 500 g for 10 minutes at 4°C. The supernatant was removed and nuclei re-suspended in 50 µl of omni-ATAC transposition mixture.

Nuclei extraction for scATAC-seq on tissue samples was similar to that used for bulk tissue ATAC-seq with some distinctions. Tissue was transferred to a microcentrifuge tube with 500 µl of cold lysis buffer. A microcentrifuge pestle was used to homogenise the tissue by 5¼ turns after which the tube was placed on ice. After vortexing every 10 minutes for 1 hour, 400 µl wash buffer was added to the tube and mixed by pipetting. 40 µm Flowmi tip strainers (Merck, BAH136800040) were used to filter single nuclei in solution into a fresh tube. Per sample, 3 strainers were used to filter 300 µl of the nuclei solution each. Nuclei were centrifuged at 500 g for 10 minutes at 4°C and re-suspended in nuclei buffer (10X Genomics, PN2000153).

### snRNA-seq analysis

For snRNA-seq analysis, ambient RNA contamination was first removed using scAR (Sheng et al., 2022). The resulting decontaminated dataset was filtered to retain cells expressing at least 200 genes and genes detected in a minimum of 10 cells. Data were further processed using Scanpy (Wolf et al., 2018). First, normalisation was performed using Scanpy’s normalize_total function with target_sum=1e6, resulting in expression values comparable to counts per million (CPM). Normalised counts were subsequently log-transformed using log1p. Next, highly variable genes (HVGs) were identified using Scanpy’s highly_variable_genes function with the parameters, min_mean=0.0125, max_mean=5, and min_disp=0.5, yielding 3,507 HVGs. These genes were used for principal component analysis (PCA). The first 40 principal components were then used to construct a nearest-neighbour graph, followed by Leiden community detection to identify cell clusters.

Cluster-specific marker genes were identified using a t-test-based differential expression analysis and were used to assign biological cell-type annotations to each cluster. Based on these annotations, stromal and malignant epithelial (cancer) cell populations were selected and analysed separately. Each population was subsequently re-clustered independently to resolve finer cellular subtypes. The resulting stromal and cancer subtype annotations were used for all downstream analyses.

To create local spatial density maps of gene expression in transcriptional state space, cells were first represented in the low-dimensional UMAP embedding (adata.obsm[“X_umap”]), and the expression level of each of the gene was extracted for each cell. A k-nearest neighbour graph (k = 50) is then constructed in UMAP space, and for every cell, the mean expression across its 50 nearest neighbours is calculated. This neighbourhood averaging produces a smoothed expression score (smooth_score) that reduces cell-to-cell noise and highlights regions of the transcriptional landscape enriched for specific gene-expressing cells. To focus on areas with substantial local enrichment, smoothed scores below a predefined threshold (0.1) are masked and set to missing values. The resulting thresholded scores are visualized on the UMAP embedding using a continuous colour scale, where coloured regions represent neighbourhoods with locally elevated gene expression and grey regions indicate areas below the enrichment threshold. This approach identifies transcriptional territories or niches in which positive cells for a specific gene are concentrated, providing a density-based view of gene activity rather than in individual cells.

Signet-ring cell programme activity in bulk RNA-seq samples was quantified using gene signature scoring in Scanpy. An initial signature consisting of 16 of the highest correlated genes with *MUC2* in the single cell clusters, was used to calculate a signet-ring score for each sample. In addition, marker genes identified from the signet-ring cell cluster (Cluster r2) in the single-cell snRNA-seq dataset were ranked by differential expression and used to generate gene signatures of increasing size (top 20, 30, 50, 75, 100, 150 and 191 genes). Signature scores were calculated using the score_genes function in Scanpy, which compares the average expression of signature genes with matched control genes of similar expression levels. The resulting scores were used to assess the enrichment of signet-ring cell-associated transcriptional programmes across bulk RNA-seq samples.

### Gene ontology enrichments

Gene ontology enrichments were determined using Metascape (for snRNA-seq-derived clusters; Zhou et al., 2019) or Enrichr (for spatial transcriptomic-derived clusters; Kuleshov et al., 2016). For each snRNA-seq-derived cancer cluster, all significant differential genes were taken based on log_2_-fold changes >1 when analysed against all other clusters (clusters 1-5; 183, 291, 500, 259 and 472 respectively). For spatial transcriptomic-derived clusters, the top 200 most significant genes in each cluster were used.

### Copy number variation inference

To infer copy number variations (CNVs) from snRNA-seq data, we used inferCNVpy (v0.6.1), a scalable Python implementation of the inferCNV algorithm (Tickle et al., 2019). Non-malignant stromal cell clusters were designated as the reference cell population. Log-fold change expression ratios were calculated for all single cells relative to the mean profile of reference stromal cells. Genomic regions were smoothed sequentially across chromosomes using a sliding window approach, followed by cell-centric median centring and standard deviation-based dynamic thresholding to remove low-level signal noise. For each cell, an overall CNV score was calculated by computing the mean squared deviation of smoothed expression ratios across the genome, quantifying the total magnitude of genomic gains and losses relative to the reference baseline. The resulting cell-level CNV profiles and scores were subsequently used to generate whole-genome and chromosome summary heatmaps to distinguish malignant populations from diploid stromal cells.

### Cell-cycle signature identification

Cell cycle phases were assigned to individual cells using Scanpy’s sc.tl.score_genes_cell_cycle function based on the expression of canonical S-phase and G2/M-phase marker genes (Tirosh et al., 2016).

### snATAC-seq data analysis

snATAC-seq data were processed using ArchR v1.0.2 with the hg38 human reference genome. Arrow files were generated using the createArrowFiles() function. During quality control, cells were retained only if they exhibited a transcription start site (TSS) enrichment score of at least 4 (minTSS = 4) and contained a minimum of 1,000 uniquely mapped fragments (minFrags = 1000). These thresholds were selected to remove low-quality nuclei while retaining sufficient biological diversity for downstream analyses. A GeneScoreMatrix was generated during Arrow file creation (addGeneScoreMat = TRUE), enabling estimation of gene activity from chromatin accessibility patterns surrounding gene transcription start sites. Gene scores were subsequently used for cell-type annotation and integration with transcriptomic data.

Potential doublets were identified using the ArchR addDoubletScores() function. Doublet scores were calculated using UMAP-based nearest-neighbour projection, with the number of neighbouring pseudo-doublets considered set to k = 10 and 20 nearest neighbours used during doublet projection. Predicted doublets were removed using filterDoublets(). Following quality-control filtering and doublet removal, a total of 1,527 high-quality cells were retained for downstream analyses.

Dimensionality reduction was performed using the iterative latent semantic indexing (Iterative LSI) approach implemented in ArchR via the addIterativeLSI() function using the TileMatrix. First, an initial LSI transformation is computed using highly accessible genomic tiles to identify coarse-grained clusters of cells. Accessibility profiles are then aggregated across these preliminary clusters, allowing identification of genomic regions exhibiting the greatest variability between cell populations. These variable accessibility features are subsequently used in a second LSI iteration, generating a lower-dimensional representation that more effectively captures biological variation while reducing technical noise and batch-associated effects.

Cell clustering was performed using ArchR’s addClusters() function, which applies Seurat’s graph-based community detection framework to the reduced-dimensional space. Cellular relationships were visualised using Uniform Manifold Approximation and Projection (UMAP). Cluster identities were initially inferred by examining marker genes derived from the GeneScoreMatrix, where chromatin accessibility proximal to genes was used as a proxy for transcriptional activity.

To improve cell-type annotation, snATAC-seq data were integrated with matched single-nucleus RNA sequencing (snRNA-seq) data using ArchR’s addGeneIntegrationMatrix() function. Integration was based on comparison of the snATAC-seq GeneScoreMatrix with the snRNA-seq gene expression matrix. Underlying alignment was performed using Seurat’s FindTransferAnchors() framework, which identifies cross-modal correspondences between cells from different sequencing technologies. ArchR parallelizes this procedure by subdividing cells into smaller groups, enabling computationally efficient integration of large datasets. Through this process, each snATAC-seq defined cell was assigned a predicted transcriptional profile and corresponding cell-type label derived from the most similar snRNA-seq cell. Cell identities used in downstream analyses were determined by combining GeneScoreMatrix-derived marker gene analysis with RNA-based label transfer results.

Accessible chromatin regions were identified using MACS2 peak calling as implemented in ArchR. A consensus peak set was generated using the addReproduciblePeakSet() function, which constructs reproducible peaks from pseudo-bulk replicates generated from individual cell clusters. To minimise bias arising from small pseudo-bulk groups, peak calling was constrained by limiting the maximum number of peaks contributed per cell group. The resulting merged peak set was subsequently used to generate peak accessibility matrices for downstream analyses. Cluster-specific marker peaks were identified using the getMarkerFeatures() function, enabling characterization of regulatory elements associated with individual cellular populations.

To investigate regulatory programs underlying differential chromatin accessibility, transcription factor motif annotations with default motifs of CIS-BP were added to the consensus peak set using the addMotifAnnotations() function. This procedure generates a binary motif-by-peak matrix indicating the presence or absence of known transcription factor binding motifs within each accessible region. Motif enrichment analyses were subsequently performed on marker and differentially accessible peaks to identify candidate transcription factors that may regulate cell type-specific chromatin accessibility programs. In addition to the CIS-BP motif enrichment analysis, a complementary motif enrichment analysis was performed using the Vierstra archetype motif database in ArchR (motifSet = “vierstra”, collection = “archetype”; Vierstra et al., 2020). This approach uses clustered, non-redundant motif archetypes to reduce redundancy among related transcription factor motifs and was applied to selected differential accessibility analyses. Trajectory analysis was performed using ArchR’s addTrajectory() function to model dynamic chromatin accessibility changes across cellular states. A pseudotime trajectory was constructed using a predefined backbone extending from cluster C3 to cluster C2, allowing inference of progressive epigenomic changes associated with cellular transitions. Gene accessibility, peak accessibility, and transcription factor activity dynamics were subsequently examined along the inferred pseudotime axis to identify regulatory programs associated with state transitions.

### Chromosomal amplification identification

To identify and remove focal chromosomal amplifications from ATAC-seq data, we first started with generating pseudo-bulk chromatin accessibility tracks for each cell cluster using the getGroupBW() function in ArchR (tileSize = 100 bp, normMethod = “ReadsInTSS”). For each 100 bp genomic tile, Tn5 transposase insertion events were summed across all cells within a group, while limiting the contribution of any individual cell to a maximum of four insertions per tile to reduce the influence of highly accessible outlier cells. The resulting insertion counts were normalised by the total number of reads mapping to transcription start site (TSS) regions across all cells in the group, thereby accounting for differences in sequencing depth and sample quality. The normalised accessibility values were exported as BigWig tracks, where the score associated with each genomic position represents the relative chromatin accessibility signal and enables direct comparison across cell groups.

We then imported the genome-wide accessibility tracks into R using the rtracklayer package. Importantly, while ArchR calculates chromatin accessibility using fixed 100 bp genomic tiles, amplification detection was not performed directly on these tiles. Instead, the analysis was conducted on the genomic intervals stored in the exported BigWig files. BigWig files compress consecutive genomic positions with identical accessibility values into single intervals, producing a variable-length representation of the accessibility signal. Consequently, amplification detection operated on these native BigWig intervals rather than a fixed-width tiling scheme, allowing the boundaries of amplification domains to adapt naturally to the underlying chromatin accessibility landscape and avoiding the need to impose arbitrary genomic window sizes. Signal intervals from all BigWig files were combined into a single genomic dataset while retaining their corresponding normalised accessibility score. Regions exhibiting exceptionally high accessibility (score > 1.75) in one or a subset of clusters were designated as candidate amplification sites, representing loci with accessibility levels substantially exceeding the genome-wide background. For each candidate interval, neighbouring intervals extending approximately 5,000 intervals upstream and downstream were collected to capture the broader spatial extent of the putative amplification event. Intervals with minimal accessibility signal (score ≤ 0.0005) were subsequently removed, and the remaining intervals were converted into genomic ranges and merged using an iterative interval-reduction procedure. First, adjacent intervals separated by less than 1 kb were merged to generate contiguous candidate amplification domains. A second round of merging was then performed on regions exceeding 100 kb in length that were separated by less than 500 kb, enabling the consolidation of large amplification events spanning extended genomic territories. The resulting amplification domains were exported as BED-formatted annotations and intersected with the original fragment files using bedtools intersect. Fragments overlapping these regions were classified as amplification-associated events and removed prior to downstream analyses. This data-driven approach leverages both the magnitude and genomic continuity of chromatin accessibility signals to identify broad amplification-derived events while preserving genuine accessibility patterns elsewhere in the genome.

### Identification of transcription factor regulons

We performed enhancer-driven gene regulatory network (eGRN) inference using SCENIC+ (v1.0a2) (Gonzalez-Blas et al., 2023), which enables the integration of separate single-cell RNA-seq (snRNA-seq) and single-cell ATAC-seq (snATAC-seq) datasets for regulatory network reconstruction. Initially, snRNA-seq and snATAC-seq data were processed independently using standard quality-control, normalization, dimensionality reduction, and clustering workflows. The snATAC-seq data were further subjected to topic modelling and identification of candidate cis-regulatory regions, while cell type annotations were harmonized across modalities. Because the transcriptomic and chromatin accessibility profiles were generated from different cells, we created pseudo-multiome metacells by matching snRNA-seq and snATAC-seq cells with shared cellular identities, thereby enabling cross-modal integration. SCENIC+ was then used to identify transcription factor binding motifs within accessible chromatin regions, infer enhancer-to-gene relationships through correlation analyses, and integrate transcription factor-to-enhancer and enhancer-to-gene interactions into enhancer-driven gene regulatory networks (eGRNs). Downstream analyses included quantification of regulon activity across cell populations, identification of cell type-specific regulatory programs, prioritization of key transcription factors controlling cellular states, characterization of enhancer-mediated regulatory mechanisms, and visualization of regulatory network architecture.

In Fig.4E, over-representation analysis (ORA) was performed to identify transcription factor (TF) regulons significantly enriched among marker genes characteristic of the signet ring cell cluster. Analyses were conducted using the top 100 ranked marker genes. For each TF regulon, overlap between marker genes and SCENIC+ target genes was evaluated using a one-sided hypergeometric test against a background consisting of all genes represented within the SCENIC+ regulatory network. P-values were corrected for multiple testing using the Benjamini-Hochberg false discovery rate (FDR) procedure.

### Data availability

Single cell sequencing data are available on ArrayExpress at: E-MTAB-17713 (spatial transcriptomics), E-MTAB-17709 (snATAC-seq), E-MTAB-17711 (Multiome).

## Results

### Spatial transcriptomic analysis of OAC signet ring cancer

We implemented a stepwise multi-omic strategy to define the OAC signet ring cell state and initially we asked whether signet ring-associated transcriptional programmes could be spatially resolved within an SRC-positive OAC tumour. To address this, we employed spatial transcriptomics using the 10x Genomics Visium platform using an exemplar case (patient P1-c457) who was previously diagnosed with signet ring adenocarcinoma based on histological analysis. Eleven different clusters were identified based on distinct sets of expressed genes that are enriched relative to other clusters (designated as spatial transcriptomic (st)-derived clusters st0-st10; Fig. 1A). Marker genes for each cluster were identified (Supplementary Table S1) but apart from clusters st5, st7 and st9, few markers were highly unique to a particular cluster (Fig. 1B). Clusters st1-5, st7, and st10 all showed strong enrichment of *CREB3L1* expression. Subsequent analyses (see Supplementary Fig. 4B) identified amplifications of the *CREB3L1* locus, leading us to designate these as enriched for cancer cells. Among these cancer cell clusters, *SPINK4* was identified as a key marker for clusters st2 and st7 and has previously been identified as a key marker of mucinous adenocarcinoma cells in colorectal cancer (Hu et al., 2023). Based on this and the presence of genes encoding mucins such as *MUC2* and *MUC13* (Supplementary Table S1A), we tentatively designated clusters st2 and st7 as putative signet ring-enriched regions. These putative signet ring clusters were spatially confined (Fig. 1C), and this is reflected by the spatially defined distribution of cells expressing their marker gene *REG1A* (Fig. 1D). Importantly, these spatially defined signet ring cell clusters overlapped with regions designated as SRC-positive by expert pathologist review (Supplementary Fig. S1B) which was particularly striking for cluster st7. At this stage, clusters, st0, st6, st8 and st9 were designated as predominantly stromal but due to the lack of unique markers were hard to define, with gene set enrichment analysis indicated that these clusters all show a mixed range of non-epithelial expression programmes including commonly occurring “smooth muscle” (Supplementary Fig. S1A).

Together, these spatial transcriptomic data identify discrete tumour regions enriched for marker genes for a mucinous-like state, providing an initial spatial framework for defining putative signet ring cell populations in OAC.

### Single-cell transcriptomic analysis reveals a signet ring cell state

While providing initial useful insights, our spatial transcriptomic data lacked single-cell resolution, reflected by the extensive overlapping markers between clusters (see Fig. 1B). We therefore used single-nucleus (sn-)RNA-seq from an adjacent section of the same patient sample (P1-c457) to resolve the malignant cell states underlying these putative signet ring-enriched spatial regions. We identified 4,977 cells that resolved into twelve different cell states/types after clustering (designated as RNA-seq (r)-derived clusters rC1-5, rS1-7; Fig. 2A). To identify cancer cells states we inferred copy number variations (CNVs) from genomic regions showing broadly elevated or diminished gene expression (Fig. 2B) which enabled us to confidently assign clusters rC1-rC5 as cancer cells (see Supplementary Fig. S2A). These assignments were verified at the single cell level (Supplementary Fig. S2B). In addition, we identified seven different stromal cell states (rS1-S7) defining the local microenvironment, namely; fibroblasts (rS1), endothelial cells (rS7), myeloid cells (rS3), T cells (rS4), B cells (rS5) and two smooth muscle subtypes (rS2 and rS6) (Fig. 2A, supplementary Fig. S2C).

**Fig. 2.**
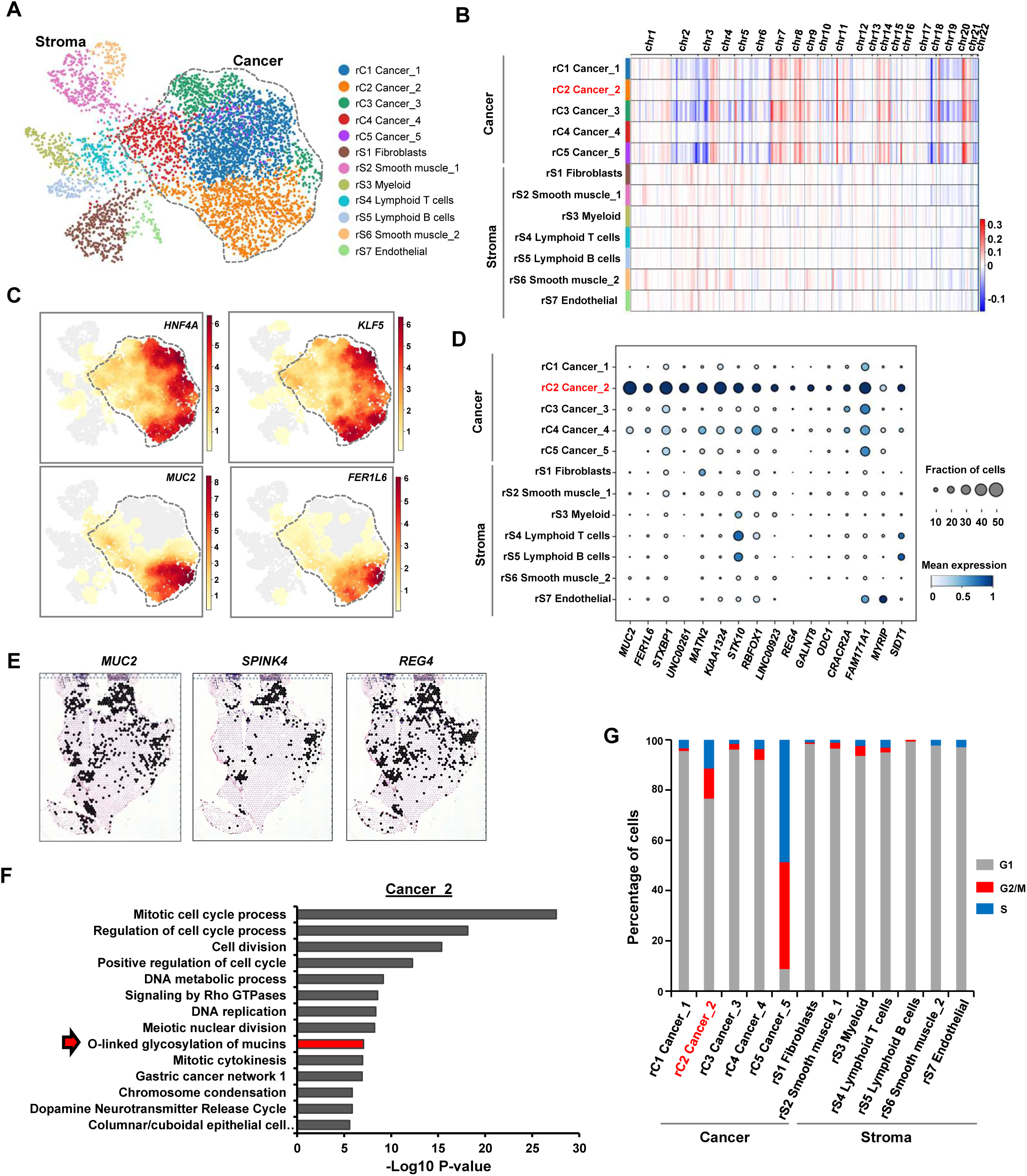
Single-cell RNA-seq-defined cancer states. (A) UMAP from snRNA-seq dataset from OAC patient P1-c457. Each cell type/state is coloured and cancer cell states are defined by the dashed line. (B) Heatmap showing inferred genomic amplifications and deletions on each chromosome for each cell cluster. (C) Pan-cancer transcription factor marker gene expression (top) and Cancer-2 cluster markers (bottom) superimposed on the UMAP using smoothed gene expression values. (D) Dotplot showing the expression of a series of *MUC2*-correlated genes across each of the cell states. (E) Expression of the indicated genes on the spatial transcriptomic map (in binarised format). (F) Top GO terms associated with the Cancer_2 cluster. (G) Proportions of cells in each phase of the cell cycle in each cell state cluster.

Each cancer cell state occupies a unique location in the UMAP although Cancer_5 was obscured by other clusters in the initial UMAP (Supplementary Fig. S2D). Individual cancer clusters expressed distinct combinations of marker genes (Supplementary Fig. S2E; Supplementary Table S2), albeit with fewer unique genes in Cancer_1 and to some extent Cancer_3. Consistent with their designation as cancer cells, clusters rC1-3 showed high expression of the OAC-associated transcription factors KLF5 and HNF4A (Fig. 2C). Among these clusters, Cancer_2 represented the strongest candidate signet ring-associated malignant state, based on the enriched expression of the mucin-encoding gene *MUC2* (Fig. 2C) and *SPINK4* (Supplementary Fig. S2F). To further characterise this cancer cell cluster, we focussed on *MUC2* which is the most specifically expressed mucin (Supplementary Fig. S2G) and has previously been associated with signet ring cells in other gastrointestinal signet-ring cell cancers (Kerckhoffs et al., 2020). We identified a set of genes whose expression was highly correlated with *MUC2* relative to their co-expression across all cell clusters (Correlation scores >0.19; Fig. 2D, Supplementary Table S3) enabling us to generate a characteristic signet ring programme based on the 16 highest correlated genes. Expression of this gene set was located in the Cancer_2 cluster (Supplementary Fig. S2F), as were individual constituent genes *FER1L6* (Fig. 2C) and *REG4* (Supplementary Fig. S2F). Importantly, cells expressing genes comprising this gene set are generally spatially co-located in the tumour (Fig. 2E). To more broadly understand the nature of each of the cancer clusters, we conducted gene ontology (GO) term enrichments on the most differentially expressed (log_2_-fold changes >1) significant marker genes for each cluster. This reaffirmed the designation of Cancer_2 as the likely signet ring cluster due to the presence of the term “O-linked glycosylation of mucins” which is not seen in the other clusters (Fig. 2F, Supplementary Fig. 3A-D). However, this cluster also had many terms associated with the cell cycle, suggesting proliferative potential. This was confirmed through determining the numbers of cells in each cluster either within (S and G2/M phase) or outside (G1 phase) the cell cycle (Fig. 2G, supplementary Fig. S2H). 23% of the cells in Cancer_2 were in the cell cycle, compared with 1-8% in any other cluster with the exception of Cancer_5 where almost all (91%) cells were in the cell cycle. This latter observation is further supported by GO term analysis and marker gene analysis where cell cycle terms (Supplementary Fig. S3A) and genes (Supplementary Fig. S2E) dominate in Cancer_5. The other cancer clusters are characterised by genes (Supplementary Fig. S2D) and GO terms associated with neuronal synapses (Cancer_4; Supplementary Fig. S3B), cytoskeletal and cell junction organisation (Cancer_3; Supplementary Fig. S3C) and various steroid-driven metabolic processes (Cancer_1; Supplementary Fig. S3D).

Finally, given the secretory-like characteristics of the signet ring cells in Cancer-2, we compared the gene expression profiles in this cluster with those found in cell types in adult upper GI tissues and in the Barrett’s disease state (Nowicki-Osuch et al., 2021). Strongest matches were to epithelial cell types found in Barrett’s oesophagus, consistent with this being the origin of OAC (Zamani et al., 2026), with particularly strong concordance with goblet cells (Supplementary Fig. S3E). This similarity was maintained among Barrett’s cell states whether the entire Cancer_2 cluster marker gene or 16 gene *MUC2*-correlated gene set was used (Supplementary Fig. S3F). The latter smaller gene set still showed high concordance even when *MUC2* was omitted from the gene set.

In summary, our snRNA-seq analysis identified a malignant cell cluster (rC2 Cancer_2) with features of a signet ring-associated state. This state strongly expresses *MUC2*, is related to Barrett’s-associated goblet cells, and enabled us to derive a gene expression programme that characterises this cancer state.

### Single-cell chromatin accessibility profiling of OAC signet ring cancer

We next asked whether the signet ring-associated transcriptional state identified by snRNA-seq was accompanied by a distinct chromatin accessibility landscape, underpinned by state-specific gene regulatory networks. To address this, we performed snATAC-seq on an adjacent section from the biopsy from OAC patient P1-c457 to identify accessible regions of chromatin harbouring putative cis regulatory elements (CREs). Initially we identified 1,527 cells that resolved into eight clusters (designated as ATAC-seq (a)-derived aC1-8) corresponding to four cancer cell clusters (aC5-8) and four stromal cell clusters (aC1-4) based on marker genes associated with differential open peaks (Supplementary Fig. S4A). However, we noticed that enriched peaks were dominated by clusters in particular chromosomal locations, and visual inspection of the UCSC genome browser revealed large tracts of reads associated with distinct chromosomal regions, indicative of amplified genomic regions (exemplified by the *FGFR2* locus; Supplementary Fig. S4B). Importantly, these amplifications were potentially driving the clustering as cluster aC6 was dominated by regions encompassing *FGFR2* and cluster aC5 by *EGFR*. These initial cancer cell clusters therefore represent three distinct genetically defined populations, derived from a single ancestor (Supplementary Fig. S4C) rather than reflecting potential common underlying epigenetic states. Moreover, peaks within these amplified regions, alongside common amplifications across all clusters, such as the one centred on *CREB3L1*, dominate the highest amplitude peaks further complicating downstream analysis. To uncover the underlying cell states, independently from these amplification events, we therefore identified all such regions (Supplementary Table S4) and subsequently removed these from the data and re-clustered cells based on the remaining ATAC-seq-derived signals (Supplementary Fig. 4A). This generated a simpler UMAP containing six clusters, of which three were exclusively composed of cells from original cancer clusters C5-C8 (Supplementary Fig. S4A) and were designated as cancer cell clusters (aC1*-3*; Fig.3A). The initial stromal clusters mapped well to the newly clustered data with newly formed cluster aC6* comprised of distinct regions corresponding to original clusters aC3 and aC4 (Supplementary Fig. 4A and D). However, while new cancer clusters aC1* and aC3* were comprised largely of cells from initial clusters aC5 and aC7 respectively, cluster aC2* was composed of a mixture of cells from cluster aC6 and aC7 (Supplementary Fig. S4A and D). This latter observation is reflected by the distribution of cells containing specific chromosomal amplifications where cluster aC2* cells nearly all show amplifications of the *CREB3L1* locus but only a subset (31%) contains *FGFR2* amplifications (Fig. 3B; Supplementary Fig. 4E). Conversely, almost all cells containing *FGFR2* amplifications are found in cluster aC2* whereas cells containing *CREB3L1* amplifications are equally distributed between clusters aC1*-3* (Supplementary Fig. S4F). Thus, although cancer cluster aC1* is still predominantly defined by cells containing the amplification of the *EGFR* locus, cancer cluster aC2* shows a mixture of amplification-defined genetic backgrounds.

**Fig. 3.**
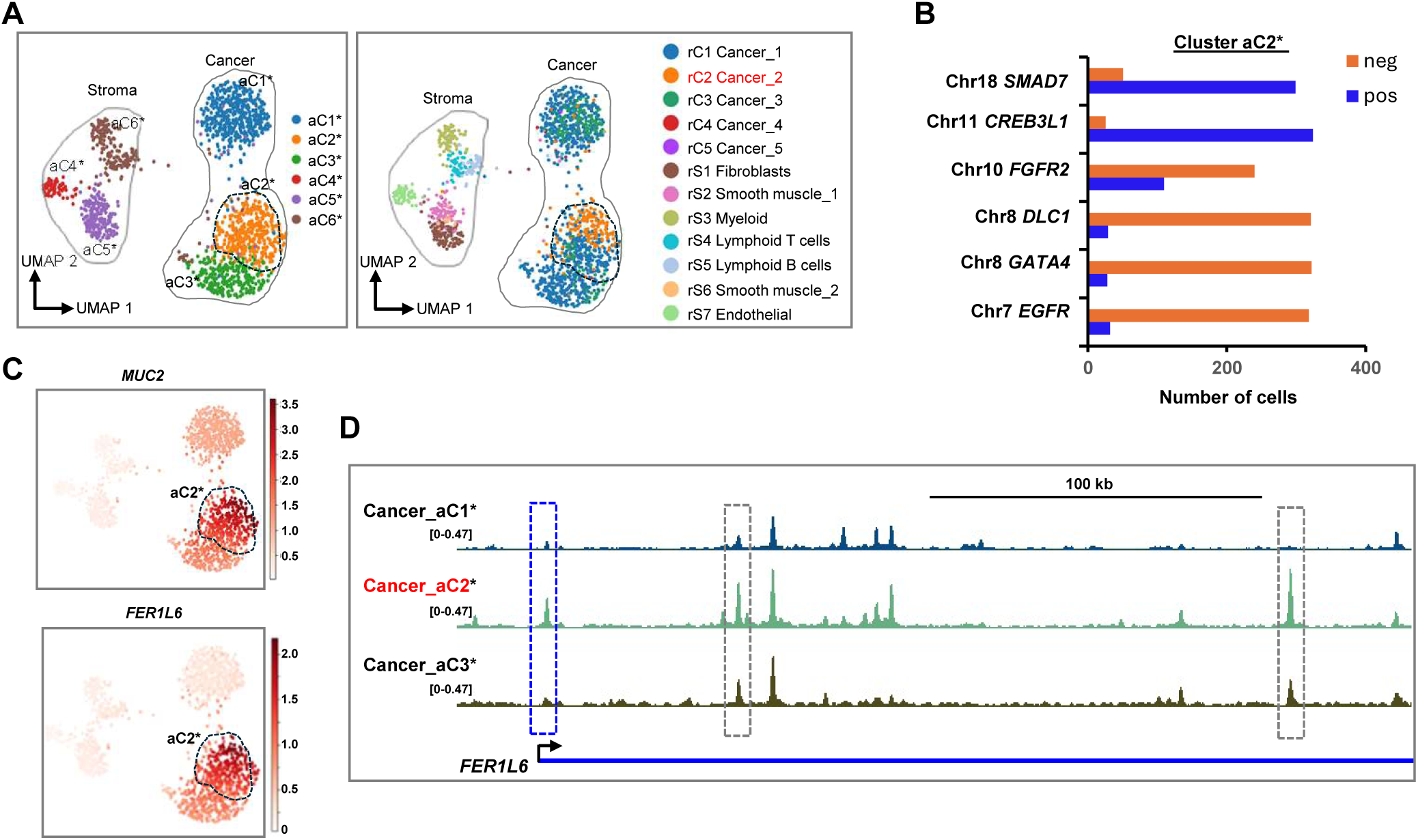
Single-cell ATAC-seq-defined cancer states. (A) UMAPs of reclustered cells using ATAC-seq data from patient P1-c457 following removal of signal from amplified regions (left) and the same clusters with cell labelling according to the cluster names from snRNA-seq data following label transfer (right). (B) Numbers of cells in cluster aC2* containing (pos) or lacking (neg) the indicated amplifications. (C) Gene integration scores superimposed on the UMAPs in (A) using snRNA-seq data from an adjacent section. (D) UCSC genome browser view of ATAC-seq signal across the *FER1L6* locus in the ATAC-seq-derived cancer cell clusters. Cluster aC2*-enriched promoter (blue) and intragenic (grey) peaks are boxed.

Having defined cell state clusters based on their underlying chromatin accessibility state rather than amplified regions, we next performed label transfer from our snRNA-seq data (matching gene expression profiles to predicted expression from chromatin accessibility) to help assign cell state identities (Fig. 3A, right; Supplementary Fig. S5A). The stromal populations mapped across well with aC4* being almost exclusively “endothelial cells”, aC5* split into three spatially defined subclusters for different “smooth muscle” and “fibroblast” populations, and C6* split into three spatially defined subclusters representing the three different “immune cell” populations. In contrast, cancer clusters aC1* and aC3* contained a mixture of intermingled rC1 Cancer_1 and rC3 Cancer_3 cells, whereas cancer cluster aC2* was also spatially separated by intermingled cells from rC1 Cancer_1 and rC3 Cancer_3 with a further defined subregion that corresponded almost exclusively of rC2 Cancer_2-related cells ie the signet ring population. To further substantiate the designation of cluster aC2* as a chromatin-defined signet ring-associated state, we examined the Gene scores for signet ring programme genes. *MUC2* and the other correlated genes, *REG4 FER1L6*, *SPINK4* exhibited the highest scores in cancer cluster aC2* (Fig. 3C; supplementary Fig. S5B). This association with cluster aC2* was also reflected at the CRE level, where both enhanced opening of promoter and putative distal regulatory elements was observed (Fig. 3D; supplementary Fig. S5C and D). More broadly, signet ring rC2 Cancer_C2 marker genes, were generally highest expressed in cluster aC2* among all cluster (Supplementary Fig. S5E).

Collectively our data reveal that after removing amplification-dominated peaks, aC2* emerges as a chromatin defined signet ring-associated state that contains cells from more than one amplification-defined genetic background. This suggests that signet ring identity in this case is at least partly separable from subclonal genotype and is associated with a distinct regulatory chromatin accessibility landscape.

### Uncovering gene regulatory networks in signet ring cells

Having identified a chromatin-defined signet ring-associated state (aC2*), we next asked which transcription factor activities and GRNs might specify or maintain this state. First, we identified DNA binding motifs that are enriched in each of the six newly identified clusters aC1*-C6* cluster (Fig. 4A; Supplementary Fig. S6A). Stromal cluster aC6* was enriched for ETS and IRF family binding motifs, consistent with our designation of this as an immune cell cluster (Satpathy et al., 2019), whereas aC4* (with little enrichment) and aC5* contained a range of motifs that did not obviously match their designated cell state compositions. However, the cancer cell clusters were clearly distinct and had preferential enrichment of different sets of binding motifs within differentially open accessible chromatin, including those identified previously as central to OAC biology (Rogerson et al., 2019; Rogerson et al., 2020; Chen et al., 2020). For example, cluster aC1* contained GATA, HNF1 and FOX motif enrichments. Cluster aC3* showed more limited enrichments with only zinc finger C2H2 motifs recovered, including the known binding sites for the OAC-associated KLF5 transcription factor. In contrast, although cancer cluster aC2* shared FOX motifs with aC1*, there was selective enrichment for OAC-associated HNF4 as well as additional motifs, chiefly for SOX, TCF and Homeodomain/HOX transcription factors.

**Fig. 4.**
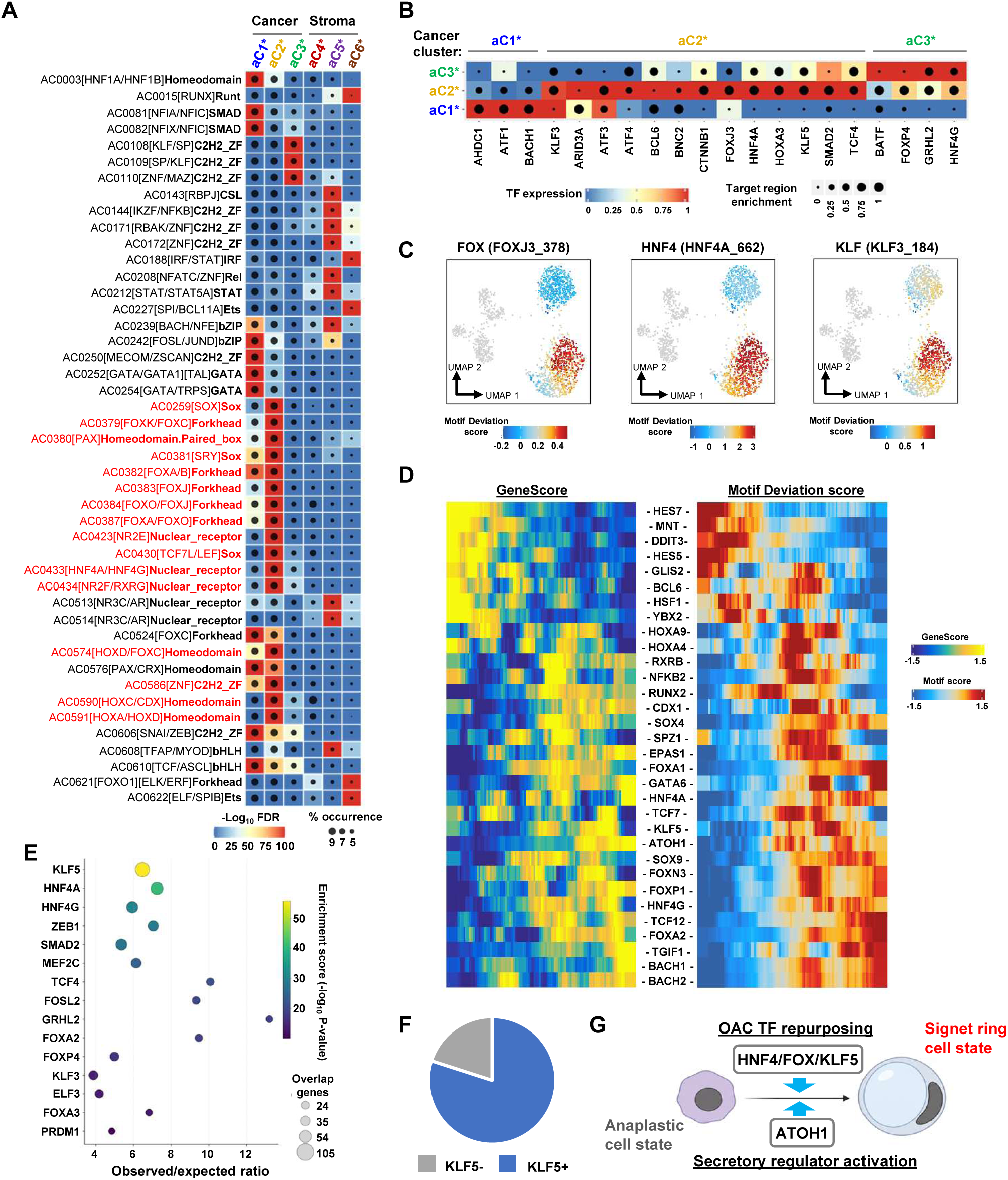
Transcription factor networks driving cancer cluster gene regulatory networks. (A) Enriched motifs in each of the clusters aC1-C6* (circles show % motif occurrence and colours the FDR). Motifs showing higher enrichment in aC2* are shown in red. (B) Heatmap-dotplot summarising the relationship between transcription factor (TF) abundance and network specificity across cell populations. The colour scale corresponds to the normalised gene expression level of the upstream transcription factor for each eRegulon. The size of each dot represents the Regulon Specificity Score (RSS), quantifying the unique activation and specific enrichment of the eRegulon within a given cell type. eRegulons are ordered based on cell-type similarity to highlight lineage-specific master regulators. (C) Motif deviation scores for the indicated transcription factor families superimposed on the ATAC-seq-derived UMAP. Preferential motif enrichment (A) is indicated above each UMAP. (D) Trajectory analysis of genescores (left) and motif deviation scores (right) according to the trajectory in supplementary Fig. S6E across cancer clusters aC3* and aC2*. (E) Enrichment of the indicated transcription factor regulons (enriched in cluster aC2*) among top 100 signet-ring cell marker genes (from cluster rC2). P-values were calculated using a one-sided hypergeometric test corrected for multiple testing using the Benjamini-Hochberg false discovery rate (FDR) procedure. Each dot represents a TF regulon; the x-axis denotes the observed-to-expected overlap ratio, dot size corresponds to the number of overlapping genes, and dot color indicates enrichment significance (-log_10_ p-value). Only significantly enriched regulons (FDR < 0.05) are displayed. (F) Pie chart showing the proportion of genes from the *MUC2*-associated gene set found in the KLF5 eRegulon. (G) Schematic model of key TFs driving transition to signet ring cell state (created using Biorender).

In a complementary approach we employed SCENIC^+^ (Gonzalez-Blas et al., 2023) to uncover direct transcription factor-driven GRNs. A distinct set of regulatory transcription factors were identified across stromal clusters aC4-6* (Supplementary Fig. S6B). We resolved these further by using our redesignated stromal subclusters after label transfer which identified a set of transcription factors associated with each cell state (Supplementary Fig. S6C). However, neither approach yielded distinct transcriptional regulators for each of the cancer clusters aC1*-C3*. Instead, a shared set of unique regulatory transcription factors were revealed compared to the stromal clusters including HNF4, GRHL2 and HOXA3 (Supplementary Fig. S6B). To further differentiate between these cancer cell clusters we reanalysed the data using clusters aC1*-C3* alone, which revealed a specific set of transcription factors dominating each cell state (Fig. 4B). Transcriptional regulators identified as enriched in cluster aC2* included HNF4, FOX, SOX, TCF and Homeodomain transcription factors, consistent with our motif enrichment analysis, but also ATF4, BCL6 and BNC2. To further validate these potential cluster aC2* regulators, we plotted motif deviation scores across the cancer samples and found FOX, HNF4 and KLF families showed graded increased activity across clusters aC3* and aC2*, with highest activity towards the periphery of aC2* (Fig. 4C).

Next, we identified transcriptional regulators whose activity varied across a cell state trajectory through cancer clusters aC3* and aC2*, culminating in the putative signet ring cell state (Fig.4D; supplementary Fig. S6D and E). The motif deviation scores (ie inferred activity) and genescores (ie inferred expression) were broadly consistent across a range of transcription factors (Fig. 4D). Among these, HNF4, FOX, SOX, TCF and Homeodomain transcription factors were again identified as cells progress towards the signet ring state, along with additional putative regulators like bZIP protein BACH1/2 and the bHLH transcription factor ATOH1. Similarly, motif analysis alone identifies enrichment of HNF4, FOX, TCF, bZIP and bHLH family binding motifs at the end of the trajectory along with potential intermediate state regulators like the TEAD family (Supplementary Fig. S6E). Importantly, TEAD proteins are the chromatin bound recipients of YAP signalling which has recently been shown to promote a permissive intermediate chromatin state for subsequent secretory cell specification (Schwayer et al., 2026). In this regard, the identification of ATOH1 was particularly noteworthy, given its links to promoting a stable secretory cell state (Yang et al., 2001), and both its promoter and putative intergenic enhancers show elevated accessibility in the aC2* cluster (Supplementary Fig. S6F), consistent with its inferred enhanced activity.

Given the range of transcriptional regulators that we have identified as potential central players in driving signet ring cell identity in cluster aC2*, we examined whether any of regulons (Supplementary Table S5) showed strong overlap with our marker genes derived from the putative signet ring cluster rC2. KLF5 was particularly enriched with over 63% of its top 100 marker genes also found in its regulon, with HNF4A being the next most prominent (46%) (Fig. 4E). Moreover, 80% of the genes in the *MUC2*-associated programme were also found in the KLF5 cluster (Fig. 4F) strongly suggesting a major role of KLF5 in defining the signet ring state.

Collectively, our data implicate a core set of TFs as being important in defining the signet ring state as defined through snRNA-seq (rC2) and snATAC-seq (aC2*) (Fig. 4G), including members of the HNF4, FOX, KLF, TCF, bZIP and bHLH families. However, among these, KLF5 emerges as a prominent candidate regulator along with ATOH1, consistent with activation of a secretory-lineage programme.

### Corroborating the signet ring defining gene sets in the OCCAMS OAC patient cohort

Next, we asked whether the molecularly defined signet ring-associated state identified in the discovery case was recurrent across independent OAC samples and detectable in a large cohort of patients. First, we examined whether our signet ring defining gene sets could be identified by superimposing gene scores derived from these gene sets on the spatial map from patient P1-c457. Gene scores derived from both the *MUC2*-correlated genes and the top 100 rC2 Cancer_2 marker gene sets identified spatially restricted regions (Supplementary Fig. S7A) corresponding to those we putatively assigned as enriched for signet ring cells based on single gene expression profiles (Fig. 2E). We next created spatial transcriptomic maps of an additional section from patient P1-c457 and two additional samples from OAC patients (Fig. 5A; Supplementary Fig. S7B and C) and asked whether our signet ring gene sets could be identified by superimposing gene set-derived gene scores on these spatial maps. In all cases, both gene sets identified discrete, spatially localised regions within these sections (Fig. 5A; Supplementary Fig. S7A and B). In patient P1-c457 these regions were corresponded largely to cluster 4 (Fig. 5A) whereas in patient P2-2e4c and P3-d20a they were assigned across several clusters (patient P2-2e4c, clusters 1 and 5, Supplementary Fig. S7B; patient P3-d20a, chiefly clusters 1, 3, 5, Supplementary Fig. S7C).

**Fig. 5.**
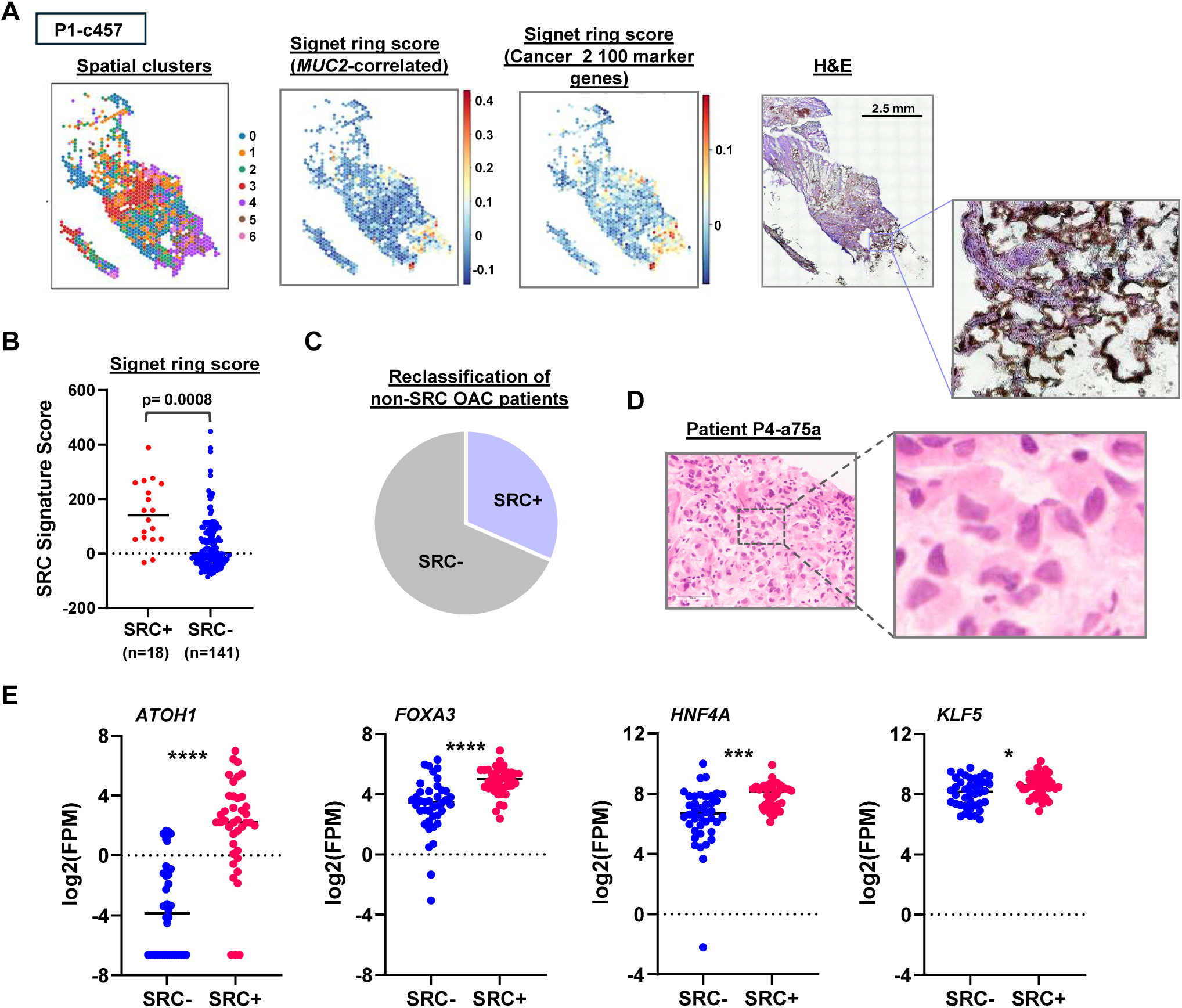
Molecular signet ring cell markers in patient samples. (A) Spatial transcriptomics-derived clusters on signet ring OAC sample (patient P1-c457)(left). Gene set scores for *MUC2*-correlated genes or the top 100 marker genes from Cancer cluster 2 are shown superimposed on the spatial cluster. H&E-stained section is also shown (right) with a zoomed in region enriched for signet ring cells. (B) *MUC2*-correlated programme gene scores in OAC patient samples scored as signet ring positive (SRC+) or negative (SRC-). P-values calculated using Welch’s two-tailed t-test. (C) Pathologist-derived reclassification of 19 high scoring SRC- patients. (D) H&E section of patient P4-a75a illustrating an SRC+ area. (E) Beeswarm plots comparing the expression of the indicated genes in the OCCAMS OAC patient RNA-seq datasets divided into upper (SRC+) and lower (SRC-) quartiles based on signet ring scores (MUC2-correlated genes). Asterisks indicate p-values; * <0.05, *** <0.001, **** <0.0001 (Welch’s t test).

To more broadly assess whether our signet ring cell defining gene sets are representative across a larger patient cohort, we partitioned 159 patients from the OCCAMS cohort into those previously scored as signet ring positive (SRC+) or signet ring negative (SRC-) by expert pathologists. We then asked whether our gene set scores could be detected in bulk RNA-seq data from these patients and found that SRC+ patients had a significantly higher score from either the *MUC2*-correlated gene (Fig. 5B) and top 100 rC2 Cancer_2 marker gene (Supplementary Fig. S7D) gene sets. Notably, several apparently SRC- patients had high signet ring gene set scores, prompting expert pathologist re-examination of a subset of these cases. From 19 randomly selected patients scoring above the SRC+ median, we found that 6 (32%) of these contained signet ring cell populations (Fig. 5C; an exemplar region from patient P4-a75a is shown in Fig. 5D).

Finally, we sought evidence in patient-derived RNA-seq data for involvement of any of the putative regulatory TFs we identified through our single cell analysis of putative signet ring cell populations. We partitioned the OAC patients from the OCCAMS cohort through comparing RNA-seq data from the highest and lowest quartile of signet ring cell gene set scores. Then we identified differentially expressed transcription factors between these comparator groups and found 36 with significantly elevated expression (>2-fold, p<0.05) in the gene set-defined signet ring population (Supplementary Fig. S8A). Prominent among these were FOX family and ATOH1 transcription factors, while other putative regulators like HNF4A and KLF5 showed only moderately enhanced expression at the RNA level (Fig. 5E). We then returned to our single cell data and asked whether any of the transcription factors with elevated expression in SRC+ patients showed evidence of increased activity in our putative signet ring populations. FOX, HOX and bHLH transcription factor binding motifs all showed graded activity that peaked in the signet ring cell state population (Supplementary Fig. S8B). Conversely, we also found a number of motifs that showed an inverse activity pattern where lowest motif opening was found in the signet ring population. This is suggestive of a potential repressive role where highest expression would lead to chromatin closing, typified by the paired_HD transcription factor ARX, a known repressor (Supplementary Fig. S8C; Cho et al., 2012).

Collectively, these data demonstrate that the molecularly defined signet ring-associated state identified in the discovery case is a recurrent feature of OAC signet ring tumours and can reveal cases in which signet ring morphology may be under-recognised.

## Discussion

Signet ring differentiation is a clinically recognised feature of a subset of oesophageal adenocarcinomas exhibiting poor clinical outcomes, but it has largely remained a histopathological designation rather than a molecularly defined cancer cell state. Here, we have delineated the gene regulatory programmes associated with signet ring tumours. The resulting picture is that OAC signet ring cells represent a Barrett’s/goblet cell-like malignant state, characterised by mucinous secretory gene expression, underpinned by a distinct regulatory chromatin landscape. This state appears to be generated through engagement of both the established OAC transcriptional circuitry and secretory-lineage-associated regulators. Importantly, the gene sets derived from this state extend throughout the OCCAMS OAC cohort. These findings therefore provide a molecular framework for understanding signet ring differentiation in OAC.

To move beyond a morphological description and identify the molecular features of signet ring cells, we adopted a strategy starting from in depth characterisation of a discovery case through using single cell transcriptomics, coupled with single cell chromatin accessibility profiling and spatial transcriptomics. This allowed us to identify characteristic gene sets which we used to demonstrate the broader significance of our results through analysing the transcriptomic profiles of dozens of OAC patients. Importantly, this analysis allowed us to identify signet ring cases that were previously missed through expert pathology review based on morphology alone, suggesting that concurrent use of molecular signatures might be of value for accurate diagnosis and phenotypic categorisation. It is possible that other samples that scored highly and yet were not initially classified as SRC+ are also misclassified even after re-review, potentially because tumour sections may miss signet ring cells, which we find to be spatially enriched rather than uniformly distributed throughout the samples.

The origin of signet ring cells remains unknown but here we show that molecularly, OAC signet ring cells resemble Barrett’s-associated goblet cells through a shared secretory programme. This places the signet ring state within a plausible differentiation axis emerging from Barrett’s/intestinal metaplasia, rather than representing an unrelated mucinous phenotype. The signet ring cancer population expresses key markers, including *MUC2, SPINK4, REG4* and related genes associated with intestinal mucinous/goblet-like differentiation reflected in overall enrichment for mucin/O-linked glycosylation pathways. Although *MUC2* has been associated with intestinal/goblet differentiation in gastroesophageal adenocarcinoma (Davison et al., 2014) and with gastric signet-ring cell cancers (Kerckhoffs et al., 2020), direct molecular evidence in OAC signet ring cells has been limited. Our data therefore extend these observations by identifying coordinated expression of *MUC2*, *SPINK4* and *REG4* within a spatially and transcriptionally defined OAC signet ring cell state. This broader secretory/goblet-like programme has not previously been molecularly resolved in this setting. These findings also raise the possibility that related secretory/goblet-like programmes operate in primary signet ring adenocarcinomas at other sites, although this will require further study.

It is unclear why patients with SRC+ cancers show poorer prognosis, but one possibility is that signet ring cells might arise from a more plastic state and hence be more adaptable and open to metastatic progression or to surviving therapy. In this context, signet ring cells may be just one of the possible endpoints rather than the direct cause of poorer prognosis. However, in addition to the secretory phenotype, the signet ring population also harbours a proliferative sub-population, suggesting that this might be one reason why SRC+ cancers are more aggressive.

The secretory phenotype of signet ring cells is underpinned by a distinct chromatin accessibility state suggesting an epigenetically driven regulatory architecture rather than simply a manifestation of genetic changes. Indeed, we demonstrate that in our discovery case, signet ring cells arise from two divergent genetically defined subpopulations; one with the initial *CREB3L1* amplification and another that has additional amplification of the *FGFR2* locus. We also find that cell states defined by additional *EGFR* locus amplifications are devoid of signet ring cells. This suggests that different oncogenic events can influence the generation of the signet ring state either positively (eg *FGFR2*) or negatively (eg *EGFR*), although further single cell analysis of multiple patient samples and functional validation would be required to substantiate this hypothesis.

This study links the signet ring state to known OAC regulatory circuitry but also identifies additional secretory/goblet-associated regulators (see Fig. 4G). The involvement of HNF4, FOXA and KLF5 transcription factors fits well with previous work on Barrett’s and OAC, which helps anchor the findings in known biology. In the case of HNF4 and FOXA proteins, these are established as core components of Barrett’s regulatory circuits and are retained and likely remodelled in OAC (Rogerson et al., 2019, Chen et al., 2020, Nowicki-Osuch et al., 2021). We previously showed that KLF5 is repurposed in OAC, chiefly to drive a proliferative signature (Rogerson et al., 2020). This may also be relevant in driving signet ring cells to a proliferative state but KLF5 is also strongly associated with the core signet ring state programmes and hence undergoes further repurposing in the context of this OAC subtype. However, we also identify new potential roles for TCF, homeodomain, bZIP and bHLH factors such as ATOH1. The latter is particularly intriguing given the known role of ATOH1 in driving a secretory phenotype (Yang et al., 2001), thereby connecting intestinal secretory lineage regulation with core OAC regulatory networks. While *ATOH1* is significantly upregulated across many patients, other transcription factors like KLF5 only show small expression changes. This points to multiple converging mechanisms for rewiring gene regulatory networks through either changing transcription factor expression or through upstream activation of pre-existing transcriptional regulators. Only the former can be inferred from traditional bulk RNA-seq approaches, whereas the latter emerge instead through single cell studies.

Overall, this study establishes signet ring differentiation in OAC as a spatially restricted, transcriptionally and epigenetically defined malignant state with implications for tumour biology and classification.

## Acknowledgements

We thank Guanhua Yan, for excellent technical assistance; Ian Donaldson, Rachel Scholey and Leo Zeef in the Bioinformatics core Facility; Stacey Holden, Michal Smiga, Claire Morrisroe and Andy Hayes in Genomic Technologies Core Facility. This work was supported by a MCRC CRUK PhD studentship to WB. The original OCCAMS study was supported by Cancer Research UK [A15874; A22720, A22131]. This work uses data provided by patients and collected by the NHS as part of their care and support. The data disclosed in the publication may only be used by not-for-profit organisations and only for academic, teaching, clinical care and educational purposes.

## Author contributions

CWB, SHY and NH performed all of the experiments and contributed to data analysis in this study. SH and AM provided expert pathologist input and SH developed the initial concept. BN provided the clinical data. SMB performed computational and bioinformatics analyses. RCF led the Cambridge team and together with ADS obtained funding. ADS led the overall study. All authors contributed to manuscript preparation and/or critically appraised manuscript drafts.

## OCCAMS consortium members

Rebecca C. Fitzgerald^1^, Paul A.W. Edwards^1,2^, Nicola Grehan^1,5^, Barbara Nutzinger^1^, Aisling M Redmond^1^, Sujath Abbas^1^, Adam Freeman^1^ Elizabeth C. Smyth^35^, Christopher M. Jones^1,5^ Maria O’Donovan^1,3^, Ahmad Miremadi^1,3^, Shalini Malhotra^1,3^, Monika Tripathi^1,3^, Calvin Cheah^1^, Dylan P. McClurg^1^, Hannah Coles^1^, Matthew Eldridge^2^, Maria Secrier^2^, Ginny Devonshire^2^, Sriganesh Jammula^2^, Jim Davies^4^, Charles Crichton^4^, Nick Carroll^5^, Richard H.Hardwick^5^, Peter Safranek^5^, Andrew Hindmarsh^5^, Vijayendran Sujendran^5^, Stephen J. Hayes^6^, Yeng Ang^6,7,13,26^, Andrew Sharrocks^13^, Shaun R. Preston^8^, Izhar Bagwan^8^, Vicki Save^9^, Richard J.E. Skipworth^9^, J. Robert O’Neill^5,9,20^, Olga Tucker^10,29^, Andrew Beggs^10,25^, Philippe Taniere^10^, Sonia Puig^10^, Gianmarco Contino^10^, Timothy J. Underwood^11,12^, Ben L. Grace^11^, Jesper Lagergren^14,22^, James Gossage^14,21^, Andrew Davies^14,21^, Fuju Chang^14,21^, Ula Mahadeva^14^, Vicky Goh^21^, Francesca D. Ciccarelli^21^, Grant Sanders^15^, David Chan^15^, Ed Cheong^16^, Bhaskar Kumar^16^, L. Sreedharan^16^ Simon L Parsons^17^, Irshad Soomro^17^, Philip Kaye^17^, John Saunders^6, 17^, Laurence Lovat^18^, Rehan Haidry^18^, Michael Scott^19^, Sharmila Sothi^23^, George B. Hanna^27^, Christopher J. Peters^27^,Krishna Moorthy^27^, Anna Grabowska^28^, Richard Turkington^30^, Damian McManus^30^, Helen Coleman^30^, Russell D Petty^32^, Freddie Bartlett^33^, Tom DL.Crosby^34^

^1^Early Cancer Institute, Dept of Oncology, University of Cambridge, Cambridge, UK

^2^Cancer Research UK Cambridge Institute, University of Cambridge, Cambridge, UK

^3^Department of Histopathology, Addenbrookes Hospital, Cambridge, UK

^4^Department of Computer Science, University of Oxford, UK, OX1 3QD

^5^Cambridge University Hospitals NHS Foundation Trust, Cambridge, UK, CB2 0QQ

^6^Salford Royal NHS Foundation Trust, Salford, UK, M6 8HD

^7^Wigan and Leigh NHS Foundation Trust, Wigan, Manchester, UK, WN1 2NN

^8^Royal Surrey County Hospital NHS Foundation Trust, Guildford, UK, GU2 7XX

^9^Edinburgh Royal Infirmary, Edinburgh, UK, EH16 4SA

^10^University Hospitals Birmingham NHS Foundation Trust, Birmingham, UK, B15 2GW

^11^University Hospital Southampton NHS Foundation Trust, Southampton, UK, SO16 6YD

^12^Cancer Sciences Division, University of Southampton, Southampton, UK, SO17 1BJ

^13^Faculty of Biology, Medicine and Health, University of Manchester, UK, M13 9PL

^14^ Guy’s and St Thomas’s NHS Foundation Trust, London, UK, SE1 7EH

^15^Plymouth Hospitals NHS Trust, Plymouth, UK, PL6 8DH

^16^Norfolk and Norwich University Hospital NHS Foundation Trust, Norwich, UK, NR4 7UY

^17^Nottingham University Hospitals NHS Trust, Nottingham, UK, NG7 2UH

^18^University College London, London, UK, WC1E 6BT

^19^Wythenshawe Hospital, Manchester, UK, M23 9LT

^20^Edinburgh University, Edinburgh, UK, EH8 9YL

^21^King’s College London, London, UK, WC2R 2LS

^22^Karolinska Institute, Stockholm, Sweden, SE-171 77

^23^University Hospitals Coventry and Warwickshire NHS, Trust, Coventry, UK, CV2 2DX

^24^Peterborough Hospitals NHS Trust, Peterborough City Hospital, Peterborough, UK, PE3 9GZ

^25^Institute of Cancer and Genomic sciences, University of Birmingham, B15 2TT

^26^GI science centre, University of Manchester, UK, M13 9PL.

^27^Department of Surgery and Cancer, Imperial College, London, UK, W2 1NY

^28^Queen’s Medical Centre, University of Nottingham, Nottingham, UK

^29^Heart of England NHS Foundation Trust, Birmingham, UK, B9 5SS.

^30^Centre for Cancer Research and Cell Biology, Queen’s University Belfast, Northern Ireland BT7 1NN.

^32^Tayside Cancer Centre, Ninewells Hospital and Medical School, Dundee, DD1 9SY

^33^Portsmouth Hospitals NHS Trust, Portsmouth, PO6 3LY

^34^Velindre University NHS Trust, Cardiff, Wales, UK, CF15 7QZ

^35^Oxford University Hospitals NHS Foundation Trust, Oxford, UK.

