## Supplementary Figures for "Multi-omic characterisation of the prognostically significant signet ring cell state in Oesophageal Adenocarcinoma"

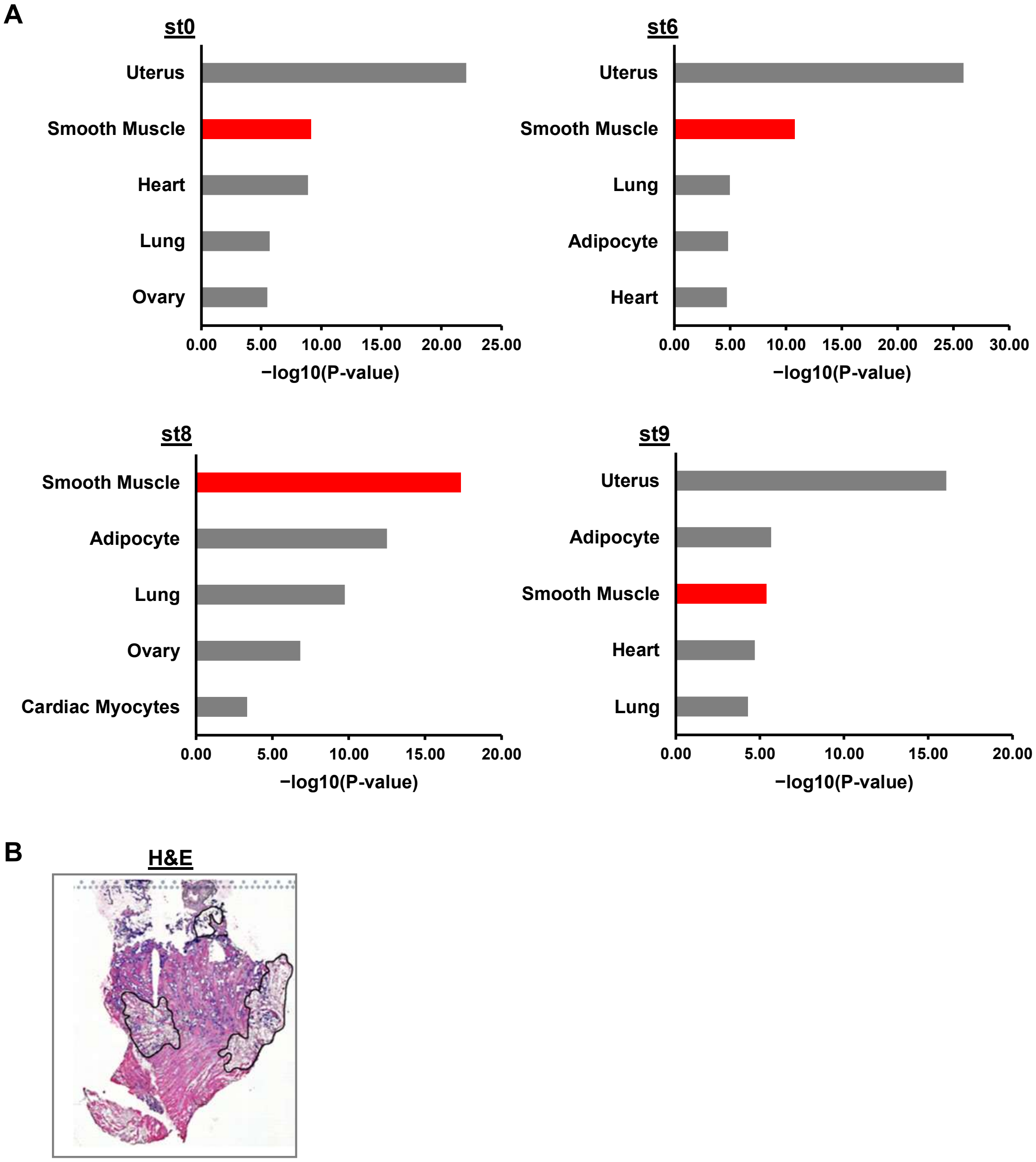


**Supplementary Fig. S1. Characteristics of spatial transcriptomic-derived clusters.** (A) GO terms associated with spatial transcriptomic-defined stromal cell clusters. The most enriched GO terms corresponding to the human gene atlas category, determined using Enrichr, for the stromal clusters st0, st6, st8 and st9 defined by spatial transcriptomics (top 200 marker genes used). The common term “smooth muscle” is highlighted. (B) H&E-stained section used for spatial transcriptomics with areas designated as signet ring-positive by expert pathologist review highlighted.

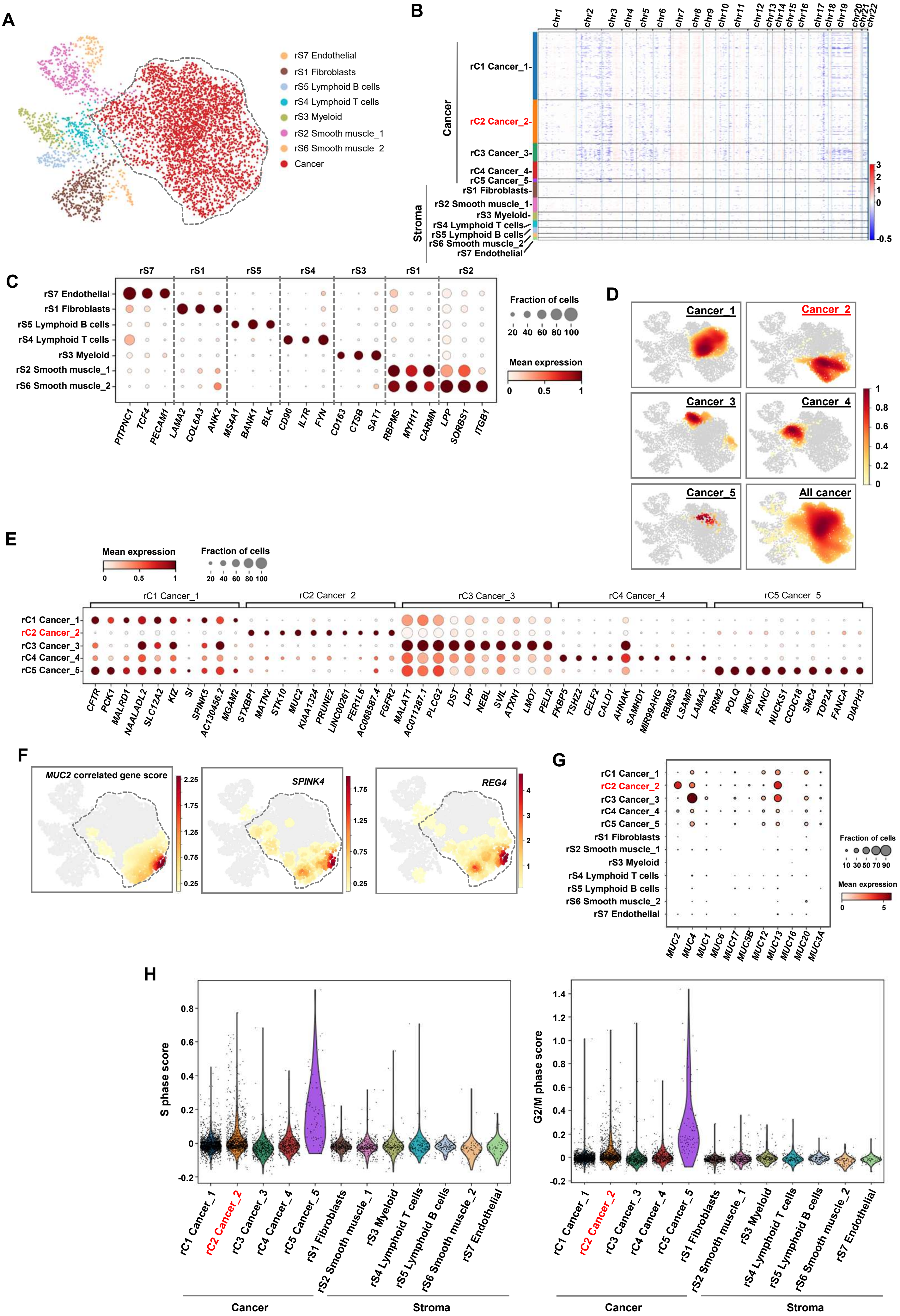


**Supplementary Fig. S2.** See legend overleaf……..

**Supplementary Fig. S2. Single-cell RNA-seq-defined cancer states.** (A) UMAP from snRNA-seq dataset from OAC patient P1-c457, highlighting cancer clusters (shown in red and defined by dashed line). (B) Heatmap showing inferred CNVs on each chromosome for each cell within the indicated clusters. (C&E) Dotplots of the relative average expression of representative markers for each of the spatially defined stromal cell clusters (C) or top ten markers for the cancer cell clusters (E). The fraction of cells expressing each marker and relative expression levels (column normalised) are represented by the size and intensity respectively, of each dot. (D) Positions of each individual cancer cluster on the UMAP shown as smoothed cell density. (F) Cancer cluster marker gene expression *SPINK4* and *REG4* and overall *MUC2*-correlated gene score (left) superimposed on the UMAP using smoothed gene expression values. (G) Dotplots of the relative average expression of all expressed mucin encoding genes for each of the spatially defined stromal and cancer cell clusters. (H) Violin plot showing cell cycle S phase (left) and G2/M phase (right) scores for individual cells in each of the snRNA-seq-defined cell clusters.

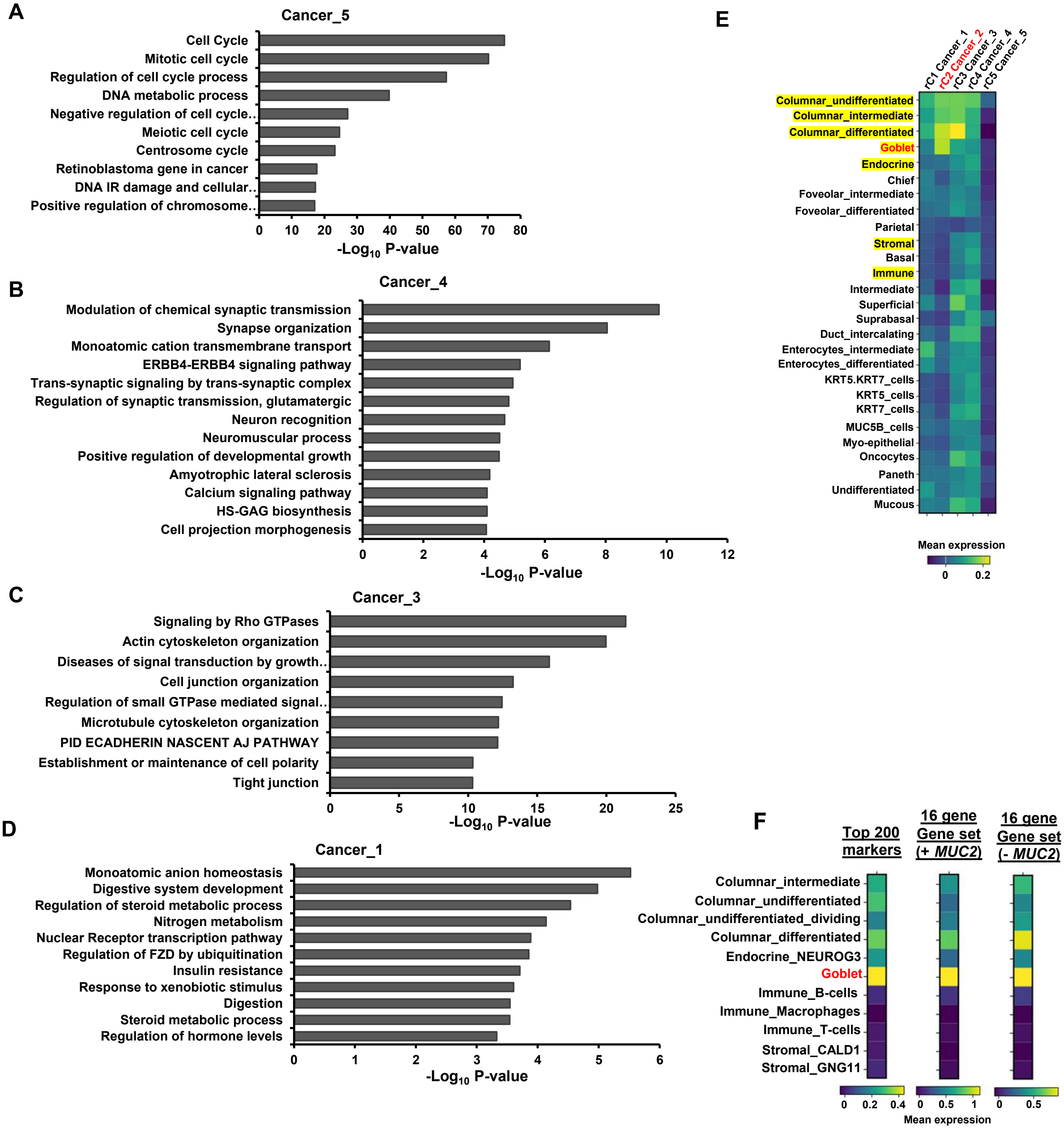



**Supplementary Fig. S3. GO terms for single cell RNA-seq-derived cancer cell clusters.** (A-D) Top GO terms associated with the cancer clusters 5, 4, 3 and 1. (E) Similarity scores between top 100 marker genes for each cancer cell cluster and the indicated adult cell subtypes from Barrett’s oesophagus, and normal oesophagus, stomach, duodenum, squamocolumnar junction and sub-mucosal glands. Cell types found in Barrett’s oesophagus are highlighted. (F) Similarity scores between the 200 marker genes for cancer cluster rC2 or the 16 gene *MUC2*-correlated gene set (with or without *MUC2* inclusion) and the indicated cell subtypes from Barrett’s patients.

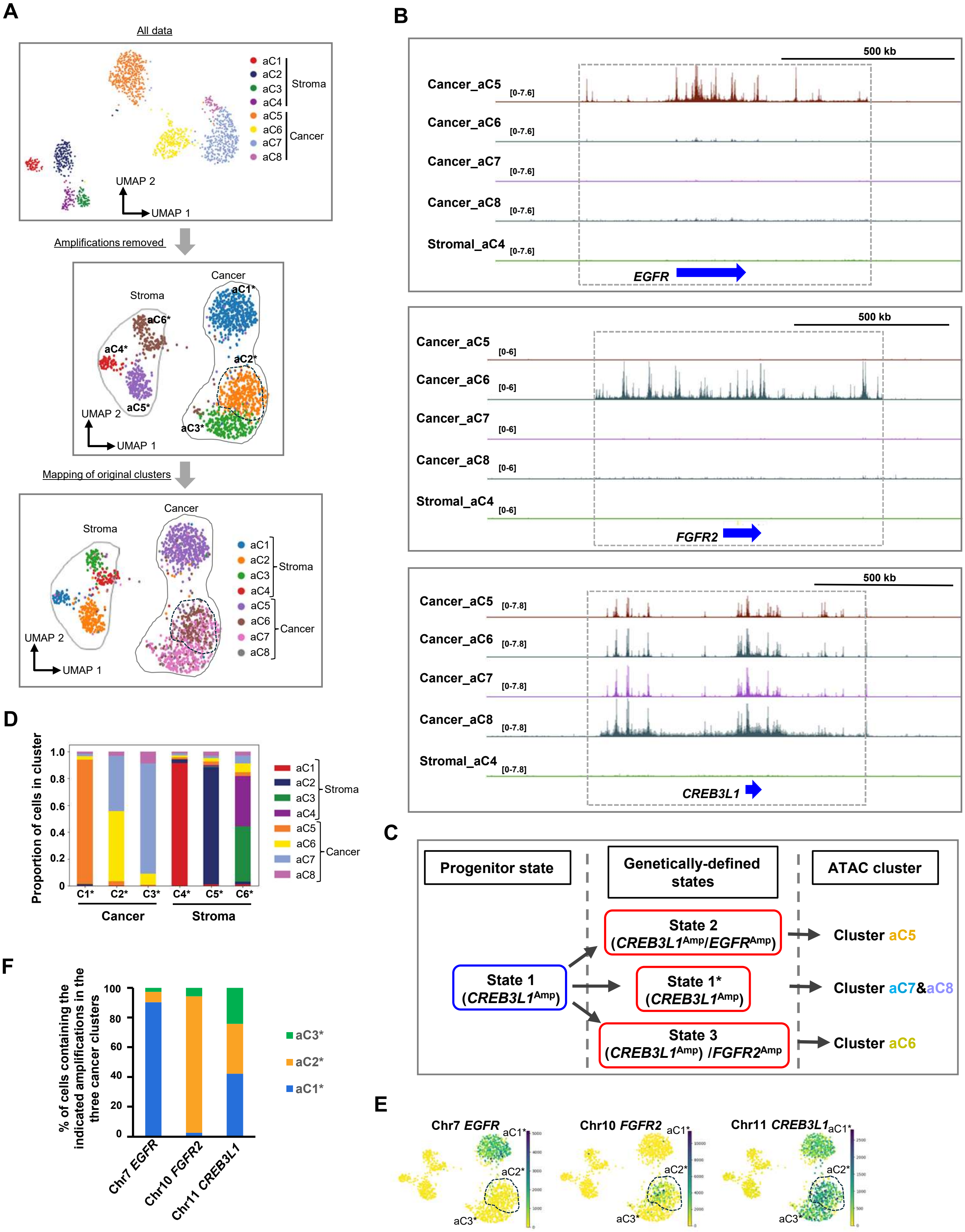


**Supplementary Fig. S4. Cell state clustering following amplification removal.** (A) Cells from clusters identified in the UMAP generated with all ATAC-seq data from patient P1-c457 (top) were remapped to the new clusters identified in the UMAP following amplification removal (middle) to reveal the locations of cells initially clustering due to influence of amplifications (bottom). (C) Diagrammatic illustration of the evolutionary path of the tumour into three distinct genetically defined states from a common precursor. Each state is confined to one cluster in the ATAC-seq-derived UMAP (see part A, top), where asterisk indicates likely additionally acquired mutational events. (D) Data from remapping are shown graphically as % of cells from original clusters mapping to the new clustering once the amplifications are removed. (E) Signal from the indicated amplified regions projected on the UMAP of the reclustered data. (F) Locations of cells containing the indicated amplified regions within the new cancer cell clusters (aC1-C3*).

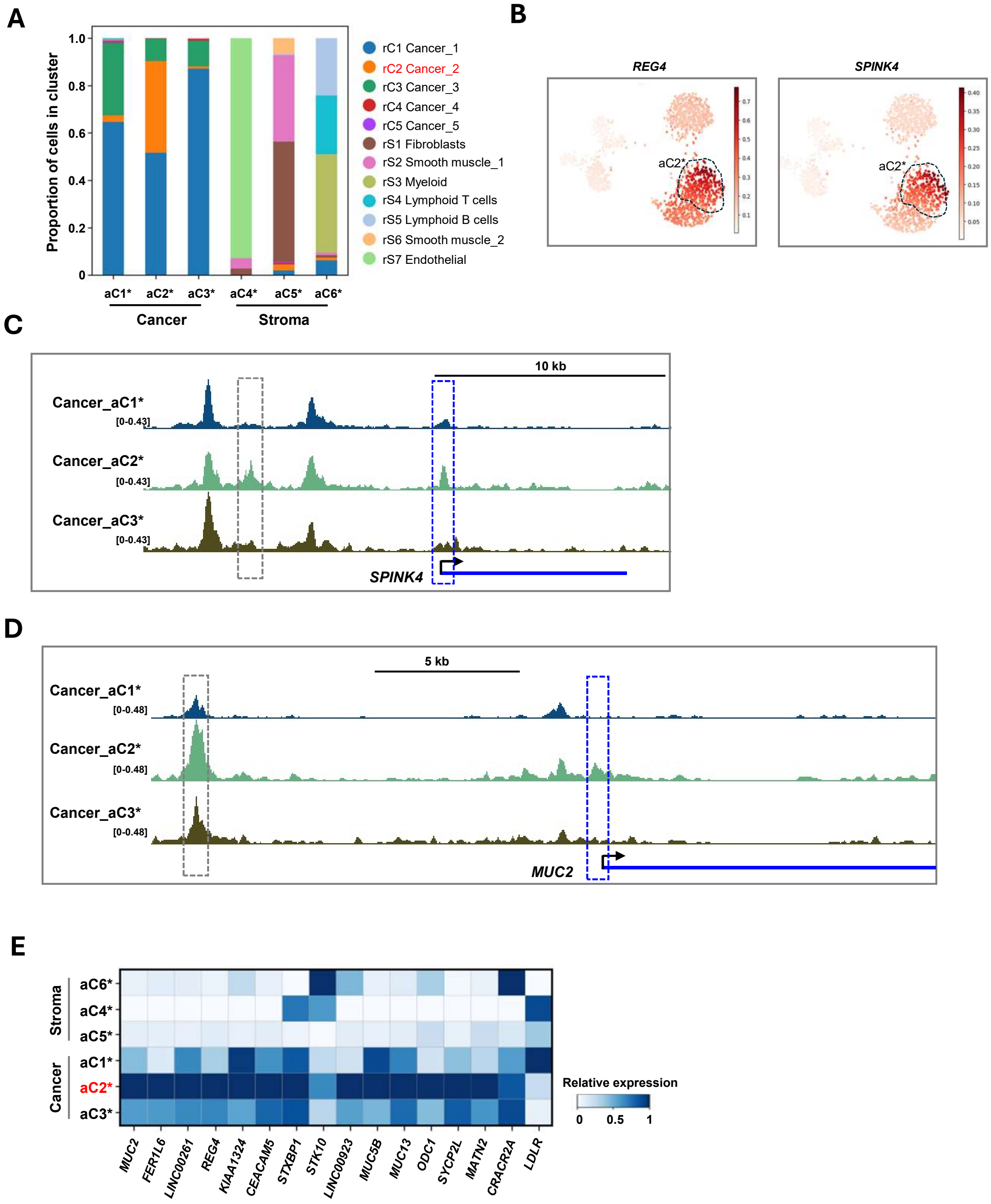



**Supplementary Fig. S5. Relationship between ATAC-seq-derived and RNA-seq-derived clusters.** (A) Percentage of cell types (designated by label transfer from snRNA-seq) present in each ATAC-derived cluster in Fig. 3A). (B) Gene integration scores superimposed on the UMAPs in (Fig.3A) using snRNA-seq data from an adjacent section (C and D) UCSC genome browser views of ATAC-seq signal around the *SPINK4* (B) and *MUC2* (C) loci in the ATAC-seq-derived cancer cell clusters. Cluster aC2*-enriched promoter (blue) and distal intergenic (grey) peaks are boxed. (E) Relative gene integration scores of the indicated Cancer-2 cluster marker genes in the six ATAC-seq defined clusters aC1-C6*. Data are column normalised.

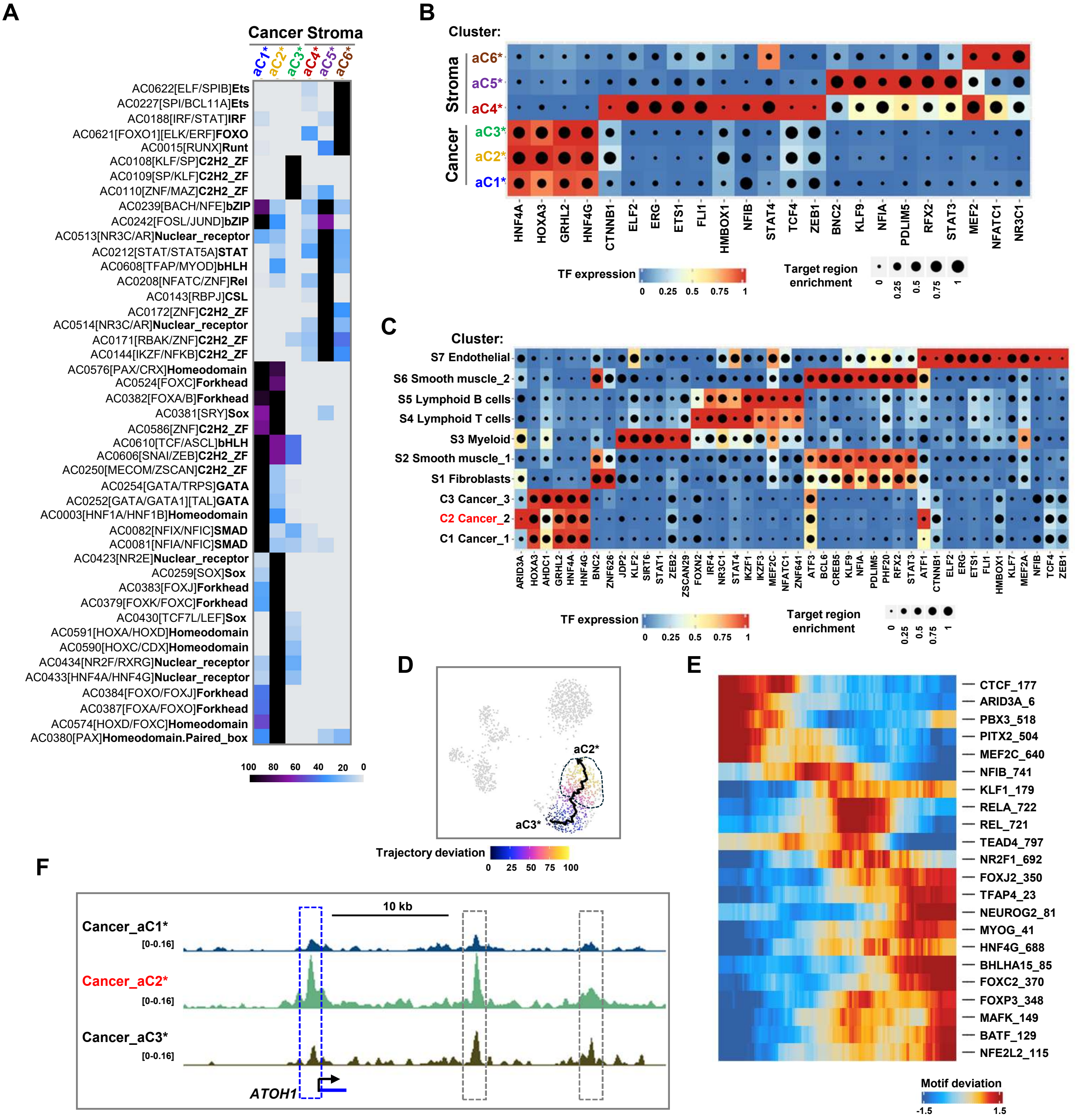


**Supplementary Fig.S6.** (A) Enriched motifs in each of the clusters C1-C6* (row normalised). (B and C) Heatmap-dotplots summarising the relationship between transcription factor (TF) abundance and network specificity across cell populations. The colour scale corresponds to the normalised gene expression level of the upstream transcription factor for each eRegulon. The size of each dot represents the Regulon Specificity Score (RSS), quantifying the unique activation and specific enrichment of the eRegulon within a given cell type. eRegulons are ordered based on cell-type similarity to highlight lineage-specific master regulators associated with ATAC-derived clusters aC1*-aC6* (B) or label transfer-defined stromal (S1-7) and cancer (C1-3) cell states (C). (D) Trajectory analysis of inferred cell state changes across clusters aC3* and aC2*. (E) Trajectory analysis of motif deviation scores (right) according to the trajectory in part E across cancer clusters aC3* and aC2*. (F) UCSC genome browser views of ATAC-seq signal around the *ATOH1* locus in the ATAC-seq-derived cancer cell clusters. Cluster aC2*-enriched promoter (blue) and distal intergenic (grey) peaks are boxed.

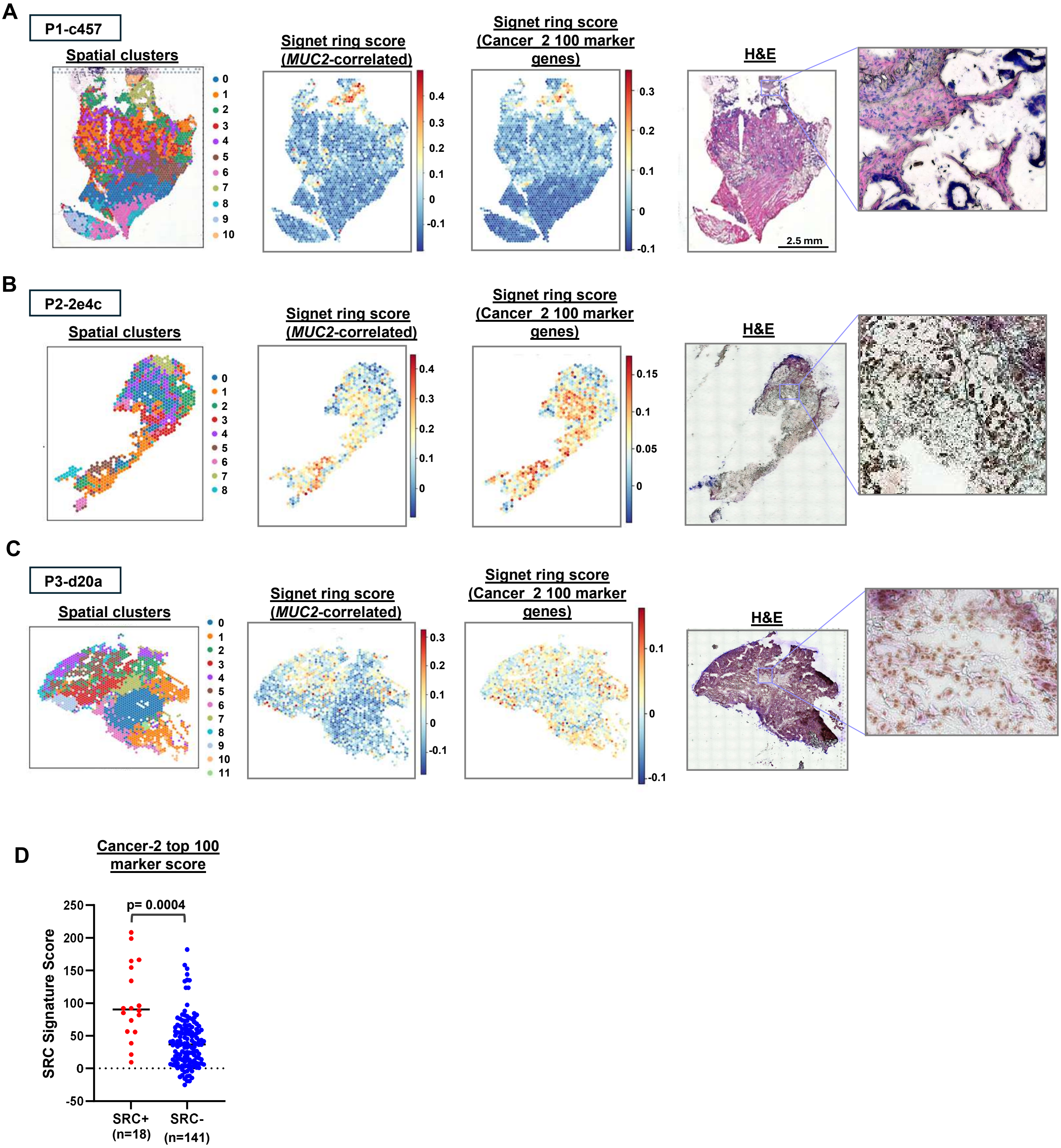


**Supplementary Fig. S7. Molecular signet ring cell markers in patient samples.** (A) Spatial transcriptomics-derived clusters on signet ring OAC samples from the indicated patients (left). Gene set scores for *MUC2*-correlated genes or the top 100 marker genes from Cancer cluster 2 are shown superimposed on the spatial clusters. H&E-stained sections are also shown (right) with a zoomed in region enriched for signet ring cells. (B) Cancer_2 cluster top 100 marker gene set scores in OAC patient samples scored as signet ring positive (SRC+) or negative (SRC-). P-values calculated using Welch’s two-tailed t-test.

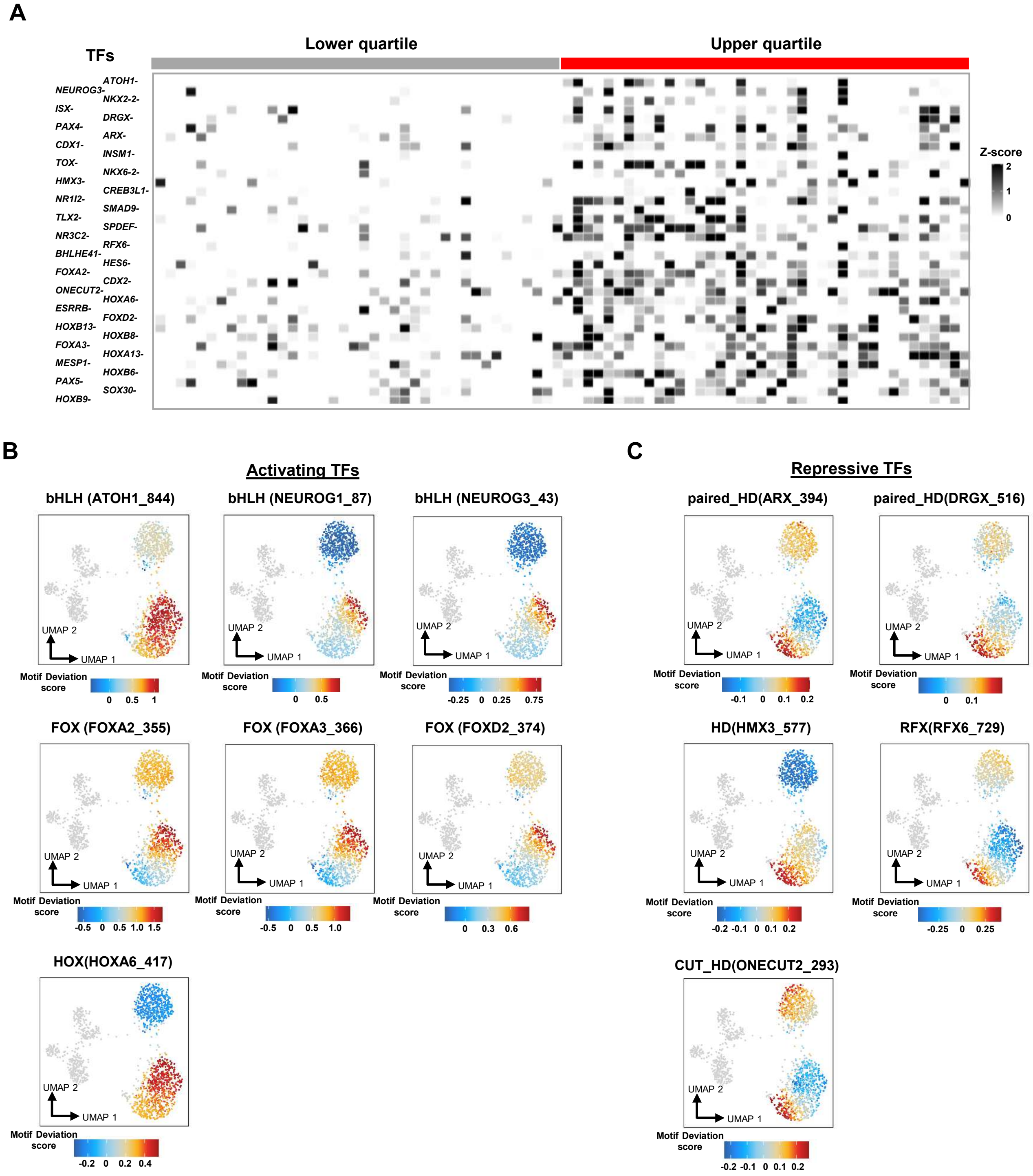


**Supplementary Fig. S8. Regulatory TFs in patient samples.** (A) Heat map showing the relative expression (row z-normalised, scale bar capped at zero and two) of the indicated transcription factors in OAC patients divided into upper and lower quartiles based on their *MUC2*-associated gene set score. (B and C) Motif deviation scores for the indicated transcription factor families superimposed on the ATAC-seq-derived UMAP. Preferential motif enrichment is indicated above each UMAP, with patterns indicating activating (B) and repressive (C) transcription factors for cancer cluster aC2* .
